# MyD88 and TRIF trade dominance in directing B cell responses

**DOI:** 10.64898/2026.12.03.771108

**Authors:** Sohret M. Gokcek, Brandon P. Theall, Alexander S. Roesler, Travis A. Benson, Remy L. Pastierik, Amir Shoja, Ece Erci, Mirna Pena, Ryu Miller, Anisha Sharma, Sahitya Jammula, Enia Brahaj, Javier Traba, Patrick L. Collins, Susan K. Pierce, Billur Akkaya, Munir Akkaya

## Abstract

Upon antigenic stimulation, B cells must expand to build an antibody response and present antigen to helper T cells to compete for selection. During microbial exposure, these cells can receive several innate signals alongside antigen-receptor stimulation. We asked how MyD88- and TRIF-dependent innate immune pathways combine to shape B cell responses. We chose CpG to probe TLR9-MyD88 signaling, poly(I:C) to probe TLR3-TRIF signaling, and LPS to examine TLR4, which uses both adaptors. Testing these ligands alone, together, and during BCR engagement revealed that their effects on B cells were more than additive. CpG maintained nutrient-acquisition receptors while blunting BCR-induced CD86 and CCR6. Although it elicited no IFN-β alone, CpG amplified the response to poly(I:C) through MyD88. IFNAR-deficient B cells revealed type I IFN feedback sustaining CD69 and CD317 during combined BCR and poly(I:C) stimulation. In LPS-stimulated B cells from knockout mice, MyD88 was permissive for survival and for relief of BCR-associated calcium and mitochondrial stress, whereas TRIF regulated the response of viable cells, supporting proliferation and IgM accumulation. RNA sequencing showed that MyD88 deficiency broadly altered the LPS-treated transcriptome, while TRIF deficiency disproportionately weakened a small set of strongly induced interferon-response genes. In cocultures of HEL-specific MD4 B cells and 3A9 T cells from transgenic mice, CpG and LPS favored B cell proliferation while curtailing cognate T cell proliferation; poly(I:C) largely preserved the T cell response. In conclusion, our data reveal a complex interplay among TLR-mediated pathways that subsequently determines the fate of an antigen-activated B cell.

## Introduction

B cells occupy a distinctive position within the adaptive immune system because they combine antigen-specific recognition with robust responsiveness to diverse innate stimuli. Through Toll-like receptors (TLRs), they respond directly to microbial ligands that do not elicit comparable direct activation in conventional T cells, allowing innate signals to influence B cell responses independently of and together with B cell receptor (BCR) engagement(*1–4*). How these inputs are integrated has consequences for the speed, quality and persistence of humoral protection, and for the maintenance of tolerance to self. Defining this integration is therefore important for understanding infection defense, autoimmune disease and the efficacy of vaccines that use innate agonists as adjuvants(*5, 6*).

During acute infection, protective antibodies may be needed before a mature germinal-center (GC) response is available. Innate signals can support antigen-activated B cells without cognate T cell help, providing an alternative source of second signals when a rapid response is required(*7, 8*). Beyond supporting survival, TLR-dependent inflammation promotes protective extrafollicular plasmablast responses during influenza infection. Sustained antigen and TLR4 stimulation after immunization can bias the early response toward this differentiation route and improve antibody-mediated protection against lethal challenge(*9*). Together with evidence that TLR9 stimulation can impair affinity maturation, these findings highlight a potential trade-off between rapid antibody output and the processes that refine and sustain humoral protection(*5, 10*). This balance is context dependent: long-lived plasma cells can also arise independently of GCs, and innate stimulation can support GC responses(*11, 12*).

Our previous work has shown that the relationship between BCR and innate signaling is more complex than additive or synergistic enhancement of activation. BCR engagement rapidly initiates metabolic remodeling, but sustained stimulation without an appropriate second signal leads to calcium-associated mitochondrial dysfunction and cell death. TLR9 stimulation or cognate T cell help can preserve mitochondrial integrity and survival when provided within a limited period after antigen encounter(*7, 13*). Studies of HPV virus-like particles in an antigen-specific human B cell line similarly showed that potent antigen stimulation and distinctive intracellular trafficking do not remove the requirement for an additional survival signal(*14*).

We have shown that the ability of an innate signal to preserve survival does not predict its effects on other B cell functions. TLR9 stimulation can support proliferation and antibody production while impairing capture of membrane-associated antigen, subsequent trafficking to antigen-processing compartments, peptide-MHC class II presentation and interactions with cognate helper T cells. These effects were associated with impaired affinity maturation(*10*). Thus, an innate signal that sustains an immediate response can simultaneously compromise functions needed for effective B cell-T cell collaboration. The consequences of TLR stimulation therefore extend beyond response magnitude to the quality of the resulting humoral response.

These observations informed the Metabolic Clock Model of B Cell Activation and Differentiation, in which BCR engagement initiates a time-limited requirement for additional signals that preserve mitochondrial function and survival. The model further proposes that the timing, strength and identity of these signals shape the functional state of the surviving B cell. It also raises the possibility that infection-associated innate signals may inappropriately rescue self-reactive B cells, allowing activation without cognate T cell recognition of the antigen presented by that B cell(*15*). This concern has experimental precedents: TLR-dependent autoreactive B cell responses can develop without T cells, and Plasmodium DNA-TLR9 signaling contributes to autoantibody-mediated anemia during malaria(*8, 16, 17*). Understanding innate second signals is therefore relevant both to timely host defense and to the risk of sustaining harmful autoreactivity.

Our studies of CpG formulations also revealed a capacity for type I interferon (IFN) responses that was not apparent from conventional measures of B cell activation. CpG-A complexed with the cationic lipid DOTAP induced type I IFN transcription and IFN-β secretion by B cells, whereas CpG-B formulations that efficiently stimulated proliferation and inflammatory cytokine production did not elicit comparable IFN production. Both TLR9-dependent and TLR9-independent components contributed to the transcriptional response(*18*). These findings showed that IFN induction depends on CpG class and delivery and can be separated from mitogenic and inflammatory activity. They prompted us to ask whether other TLR inputs, particularly those engaging different signaling adaptors, generate distinct combinations of IFN-associated, metabolic and antigen-presenting responses. Recent evidence that IFN-α promotes plasma-cell differentiation of CpG-stimulated follicular B cells further demonstrates how IFN signaling can change the outcome of a TLR response(*19*).

Recent work has further connected the regulation of B cell metabolism, antigen presentation and differentiation. Transcription factor EB (TFEB) links antigen processing and access to T cell help with susceptibility to apoptosis, while antigen-linked TLR9 stimulation supports c-Myc- and mTORC1-associated programs in GC B cells(*20, 21*). Metabolic studies have identified a BCAT1-dependent contribution to BCR-TLR9-induced mTOR activation and nutrient-transport and lipid-metabolism requirements during LPS-driven proliferation(*22, 23*). Notch2 signaling can also enable TLR3-driven proliferation and plasma-cell differentiation in B cell populations with otherwise limited responsiveness(*24*). These findings underscore the importance of both the innate stimulus and the state of the responding cell when comparing functional outcomes.

TLR3, TLR9 and TLR4 provide a focused framework for such a comparison because their canonical signaling pathways engage TRIF, MyD88, or both adaptors, respectively. The coupling of TRIF to IRF3 activation and IFN-β induction makes TLR3 and TLR4 particularly informative for examining how IFN-associated programs relate to other dimensions of B cell activation(*25*). Previous studies have established different and overlapping requirements for MyD88 and TRIF in TLR4-driven B cell proliferation, costimulatory-molecule expression and class switching(*26, 27*). Nevertheless, shared adaptor usage does not ensure equivalent outcomes, as illustrated by the distinct biological effects of the TLR7 and TLR9 signaling domains(*28*). Comparing receptor inputs therefore needs to be complemented by genetic analysis within TLR4, where either pathway can be examined in the context of a common stimulus.

What remains incompletely defined is how the metabolic, secretory and antigen-presenting responses elicited by these innate inputs relate to one another, how individual adaptors contribute to the broader LPS-associated response, and which activation features require secondary type I IFN signaling. Resolving these relationships requires distinguishing response magnitude from functional composition, while separating IFN-associated transcription, extracellular IFN abundance and signaling through the type I IFN receptor (IFNAR).

Here, we used the TLR9 ligand CpG, the TLR3 ligand polyinosinic-polycytidylic acid (poly(I:C)), and the TLR4 ligand LPS to compare MyD88-dependent, TRIF-dependent, and dual-adaptor innate inputs during BCR engagement. The question was whether signals that favor an antigen-engaged B cell also preserve its ability to stimulate a cognate helper T cell response. They did not necessarily do so: CpG and LPS supported B cell proliferation while curtailing cognate T cell proliferation, whereas poly(I:C) largely preserved the T cell response despite its weaker proliferative effect on B cells. Genetic dissection of LPS signaling revealed an asymmetry beneath this outcome. MyD88 permitted survival and relief of BCR-associated calcium and mitochondrial stress; TRIF shaped proliferation, IgM accumulation, and a focused interferon-response gene program in cells that remained viable. The pathways also interacted across receptors: CpG amplified poly(I:C)-induced IFN-β through MyD88, and type I IFN signaled back through IFNAR during BCR engagement. Together, our findings reveal how BCR signaling, TLR adaptors, and type I IFN feedback interact across B cell survival, antibody output, and cognate T cell proliferation, with the potential to shape the direction and magnitude of humoral responses.

## Results

### BCR engagement changes which responses a TLR ligand favors

Our previous work demonstrated that TLR9 stimulation selectively modifies BCR-driven responses, enhancing some outputs while opposing others(*10*). To determine how this interaction compares with other TLR inputs, we stimulated purified splenic follicular B cells with the TLR9 agonist unmethylated CpG oligodeoxynucleotide (CpG), the TLR4 agonist lipopolysaccharide (LPS), or the TLR3 agonist polyinosinic-polycytidylic acid (poly(I:C)), individually or in combination, in the presence or absence of anti-IgM to cross-link surface IgM and mimic antigen-dependent BCR engagement. We first examined the resulting surface phenotypes using barcoded flow cytometry at 24 h. Poly(I:C) alone produced relatively limited changes across the displayed markers, whereas CpG and LPS elicited broader, distinct responses that were further modified by BCR engagement (Fig. 1a).

**Figure 1.**
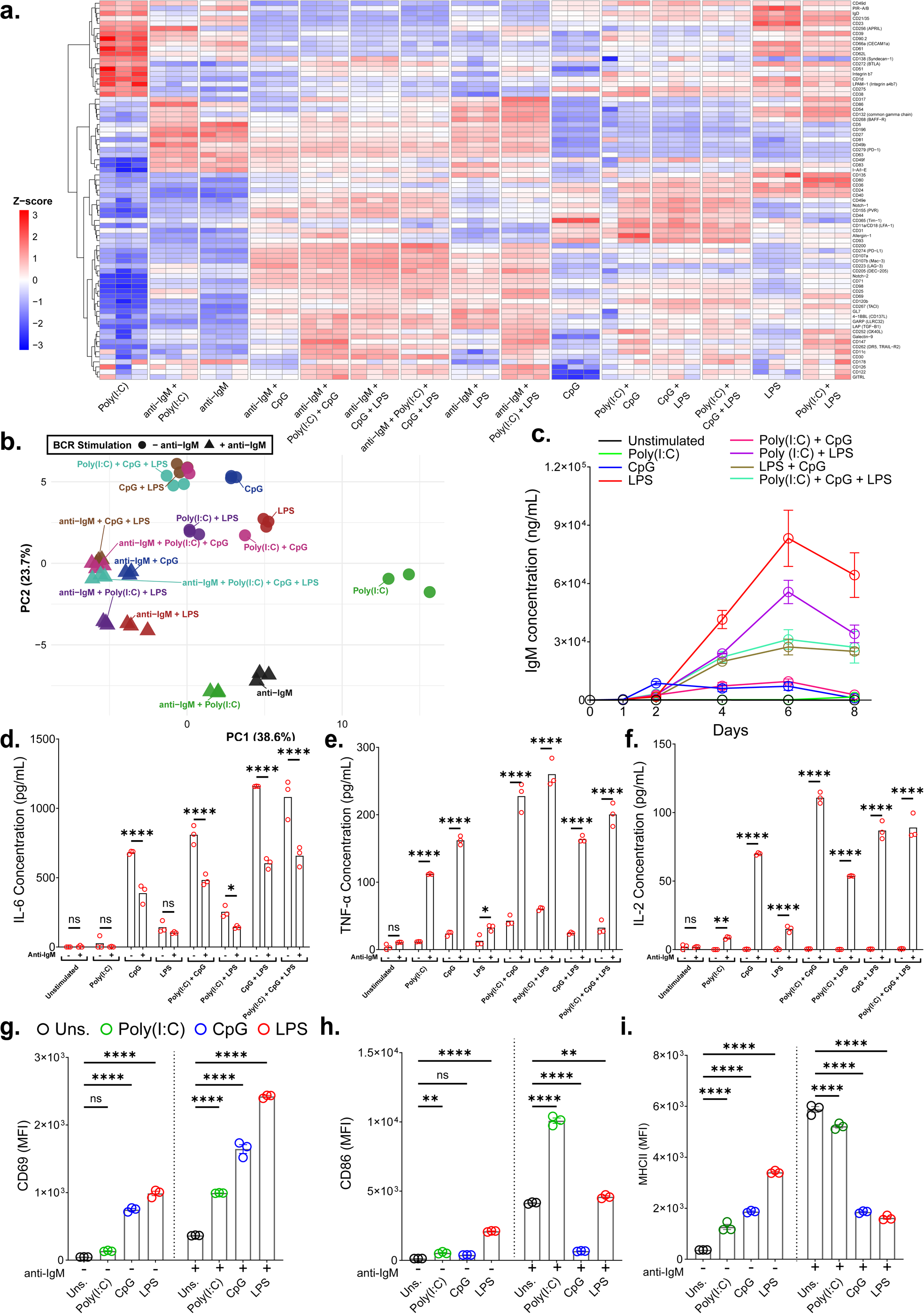
BCR engagement changes the surface and secretory responses of follicular B cells to TLR ligands. Purified splenic follicular B cells were cultured with CpG (1 μM), LPS (10 μg/mL), or poly(I:C) (10 μg/mL), alone or in the indicated combinations, with or without anti-IgM (5 μg/mL). **a,b)** At 24 h, cells were barcoded, stained with PE-conjugated antibodies to the indicated surface proteins, and analyzed by flow cytometry. Marker expression was normalized to unstimulated controls. The heatmap displays relative expression across stimulation conditions as marker-wise Z scores. In the PCA of surface-marker expression, each point represents a replicate. Point colors indicate the TLR stimulation condition. Circles denote cultures without anti-IgM and triangles denote cultures with anti-IgM. The percentages on each axis indicate variance explained. **c)** Secreted IgM measured by ELISA at the indicated times in cultures without anti-IgM. **d-f)** IL-6 (d), TNF-α (e), and IL-2 **(f)** measured by ELISA in 20 h culture supernatants. **g-i)** Surface CD69 (g), CD86 (h), and MHC-II **(i)** after 24 h, reported as mean fluorescence intensity (MFI). Bars show means, and circles in bar graphs represent biological replicates. Symbols and error bars in c show means ± SD. Data are representative of three independent experiments performed in triplicate. Annotations in d-f compare cultures with and without anti-IgM within each ligand condition. In g-i, each TLR ligand is compared with the no-TLR control within the same anti-IgM group. n.s., P > 0.05; *0.01 < *P* ≤ 0.05; **0.001 < *P* ≤ 0.01; ***0.0001 < *P* ≤ 0.001; ****P ≤ 0.0001.

The surface-marker screen revealed that BCR-TLR interactions were both marker-specific and reciprocal. Anti-IgM alone, and particularly anti-IgM combined with poly(I:C), produced prominent expression of CD86, CD83, and the chemokine receptor CCR6. These features were less pronounced when CpG was included, indicating that CpG opposed selected components of the BCR-associated phenotype. This was not accompanied by a generalized reduction in surface-marker responses. Compared with anti-IgM alone, CpG plus anti-IgM retained or increased the relative expression of CD71 (transferrin receptor) and CD98, which are involved in iron acquisition and amino acid transport, respectively. This pattern is consistent with our previous demonstration(*7*) that TLR9 signaling supports the metabolic demands of BCR-activated B cells by enhancing nutrient uptake and preserving mitochondrial function and glycolytic capacity. The combined stimulation also retained or increased expression of the immune regulatory molecules PD-L1, PD-1, and CD39. Conversely, BCR engagement diminished several features associated with CpG alone, including LPAM-1 (integrin α4β7), CD93, and TIM-1 (Fig. 1a). Thus, combined stimulation generated a distinct phenotype rather than simply reproducing a stronger version of either individual response. The inclusion of poly(I:C) and LPS revealed additional combination-dependent patterns. CD80 did not follow the same expression pattern as CD86, with particularly prominent CD80 expression following poly(I:C) plus LPS in the absence of anti-IgM. Expression of CD317, an important molecule in antiviral defense(*29*), was also most pronounced in poly(I:C)-LPS combinations, especially with concurrent BCR engagement, and this pattern was diminished when CpG was added. By contrast, CD200, the ligand for the inhibitory receptor CD200R(*30*), was expressed at relatively low levels following BCR or TLR stimulation alone but was unexpectedly prominent when anti-IgM was combined with multiple TLR ligands, including the three-ligand combination (Fig. 1a). These differences show that increasing the number of stimulatory inputs did not uniformly maximize surface-marker expression; individual combinations favored different sets of surface proteins. Principal component analysis (PCA) of the surface screen showed that TLR-stimulated cells had expression profiles distinct from one another and from anti-IgM-stimulated cells. TLR combinations also generated profiles distinct from those induced by individual ligands, with the largest changes occurring when TLR stimulation was combined with BCR engagement (Fig. 1b).

Cytokine and antibody measurements revealed further differences among these ligands (Fig. 1c-f). At 20 h, CpG was the strongest single inducer of IL-6, and adding LPS increased IL-6 further. In CpG-containing cultures, anti-IgM reduced IL-6 while increasing TNF-α and IL-2, reproducing the divergent cytokine responses we observed with CpG and BCR cross-linking(*10*). Poly(I:C) further augmented TNF-α in BCR-stimulated cultures receiving CpG or LPS. The largest IL-2 response occurred with anti-IgM, CpG, and poly(I:C) (Fig. 1d-f).

Antibody production followed a different pattern from early cytokine secretion. In cultures without anti-IgM, LPS induced the greatest late IgM accumulation, whereas CpG produced a smaller response that appeared earlier, and poly(I:C) alone produced little detectable IgM (Fig. 1c). Adding CpG, poly(I:C), or both to LPS resulted in lower late IgM concentrations than LPS alone. Notably, CpG-LPS combinations that produced high early IL-6 concentrations did not generate the largest subsequent IgM response, demonstrating that the relative magnitude of these outputs differed across stimulation conditions.

Focused analysis of CD69, CD86, and MHC-II further resolved the distinction between activation and the expression of molecules involved in T cell interactions. Anti-IgM increased CD69 expression in all three individual TLR-ligand conditions (Fig. 1g). In contrast, CD86 and MHC-II responded differently depending on the accompanying TLR input. Poly(I:C) plus anti-IgM produced the highest CD86 expression and maintained prominent MHC-II expression. CpG-containing cultures retained increased CD69 but lacked the high CD86 and MHC-II expression observed following anti-IgM alone, consistent with the selective antagonism identified in our earlier study (Fig. 1h,i;(*10*)). LPS produced a different separation of these responses: adding anti-IgM increased CD69 and CD86 but decreased MHC-II expression relative to LPS alone.

Together, these findings show that TLR identity and BCR engagement differentially regulate the surface phenotype, cytokine production, and antibody output of follicular B cells. The CpG responses reproduce established BCR-TLR9 interactions, while the poly(I:C), LPS, and combination experiments demonstrate that this pattern is not shared uniformly across TLR inputs.

### CpG and LPS favor B cell proliferation while limiting cognate CD4 T cell proliferation

The distinct effects of TLR stimulation on B cell surface phenotype prompted us to examine whether these differences extended to proliferation, antigen presentation, and the activation of cognate CD4 T cells. We first compared the proliferative responses of follicular B cells to serially diluted TLR ligands, with or without BCR cross-linking. CpG alone induced a steep concentration-dependent response that approached maximal proliferation at the higher concentrations tested, whereas LPS produced a more gradual increase and poly(I:C) alone induced little proliferation (Fig. 2a). Anti-IgM increased the response to low concentrations of CpG and enhanced LPS-induced proliferation throughout the tested range. Although poly(I:C) was a weak proliferative stimulus by itself, it increased proliferation above that induced by anti-IgM alone when the two signals were combined. Thus, the ligands differed both in their ability to induce proliferation independently and in how their effects were modified by BCR engagement.

**Figure 2.**
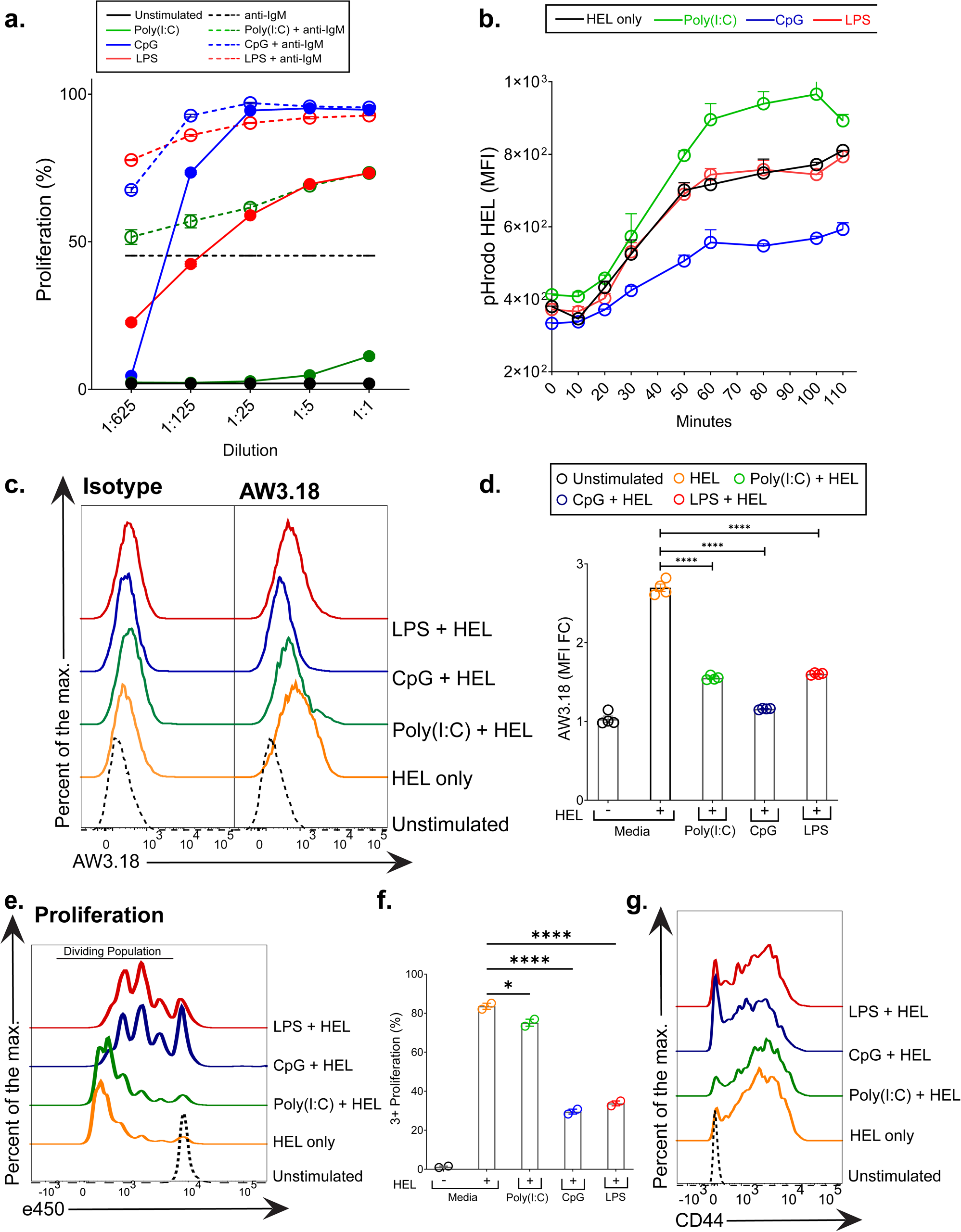
CpG and LPS promote B cell proliferation while limiting cognate CD4 T cell proliferation. **a)** Follicular B cells were cultured with fivefold serial dilutions of CpG, LPS, or poly(I:C), alone (solid lines) or with anti-IgM (5 μg/mL, dashed lines). The 1:1 concentration was 1 μM for CpG and 10 μg/mL for LPS and poly(I:C). Black lines indicate medium or anti-IgM alone. eFluor 450 dilution at 48 h was used to determine the percentage of divided cells among live B cells. **b)** MD4 follicular B cells were incubated with pHrodo-labeled hen egg lysozyme (HEL), alone or with individual TLR ligands. Flow cytometry measured fluorescence as HEL encountered acidic compartments. The black trace represents HEL alone. **c,d)** MD4-H-2ᵏ follicular B cells were cultured with HEL (1.5 μg/mL), alone or with the indicated ligands, for 24 h. Surface HEL peptide-I-Aᵏ complexes were detected with AW3.18. Representative isotype-control and AW3.18 histograms **(c)** and AW3.18 MFI normalized to isotype-control MFI (d) are shown. **e-g)** Naive HEL-specific CD4 T cells from 3A9-B10.BR mice and MD4-H-2ᵏ follicular B cells were cocultured at 1:1 for 3 days under the indicated conditions. Representative T cell proliferation dye histograms **(e)**, the percentage of T cells completing at least three divisions **(f)**, and representative CD44 histograms **(g)** are shown. In a,b, symbols indicate means ± SD. In d,f, bars show means ± SD and circles represent individual biological replicates. Data are representative of three independent experiments. Annotations compare HEL alone with HEL plus each TLR ligand, using two-way ANOVA with Tukey’s multiple-comparisons test. *0.01 < *P* ≤ 0.05; \*\*\*\**P* ≤ 0.0001.

We next examined antigen handling using pHrodo-conjugated HEL in follicular B cells from MD4 mice. HEL-associated fluorescence increased over time, consistent with exposure of internalized antigen to acidic intracellular compartments. CpG attenuated this increase, whereas poly(I:C) enhanced the signal and LPS produced a time course similar to that observed with HEL alone (Fig. 2b). The reduced pHrodo response in CpG-treated cells was consistent with our previous finding that TLR9 stimulation interferes with the trafficking of BCR-bound soluble antigen into late endosomal and antigen-processing compartments(*10*). The contrasting effects of poly(I:C) and LPS demonstrated that this antigen-handling phenotype was not shared uniformly across TLR inputs.

To determine whether these differences were reflected in productive antigen presentation, we measured surface HEL peptide-I-A^k^ complexes using AW3.18 antibody staining, which detects HEL 48-62 peptide fragments loaded onto MHC II (I-A^k^ also known as H2-A^k^)(*31*). Thus, positive staining indicates successful internalization and processing of whole HEL protein into peptide fragments, including the 48-62 segment, that are loaded onto MHC molecules and presented at the cell surface. HEL alone increased the abundance of these complexes, whereas all three TLR ligands significantly reduced the presentation-associated signal (Fig. 2c,d). The reduction was most pronounced with CpG, which brought AW3.18 staining close to the unstimulated baseline. Poly(I:C) and LPS produced intermediate reductions. Notably, the increased pHrodo signal observed with poly(I:C) did not translate into increased peptide-MHC II display, suggesting reduced post-internalization processing and MHC II loading. Similarly, LPS reduced presentation despite having little effect on the pHrodo time course. These findings indicate that the early pH-sensitive antigen-handling response does not directly predict the abundance of surface peptide-MHC II complexes measured at 24 h.

We tested whether these differences carried through to the response of a cognate T cell. In cocultures of MD4-H2-Aᵏ B cells and naive HEL-specific 3A9 CD4 T cells, HEL alone induced extensive T cell proliferation, with more than 80% of T cells completing at least three divisions. Poly(I:C) caused a modest but significant reduction in this response, whereas CpG and LPS markedly reduced the fraction of extensively divided T cells to approximately 30-35% (Fig. 2e,f). Thus, the strong proliferative responses of B cells to CpG and LPS were accompanied by reduced proliferation of their cognate T cells. Moreover, poly(I:C) and LPS produced similar reductions in the 24 h peptide-MHC II readout but substantially different T cell responses, indicating that this single presentation measurement did not fully predict the functional outcome of the coculture. CD44 expression provided an additional view of T cell activation. All HEL-containing cocultures contained CD44-high T cells, but the CpG and LPS conditions also retained prominent CD44-low populations, consistent with incomplete recruitment of T cells into the activated population.

T cells cultured without B cells and in the presence of HEL protein showed less than 20% viability and no proliferation after 72 h of culture (Supplementary Fig. 1a), confirming the absence of other potential antigen-presenting cells providing T cell stimulation. Finally, we examined whether the observed decline in T cell activation resulted directly from TLR signaling in T cells by culturing polyclonal T cells with or without TLR ligands and anti-CD3 cross-linking, with or without anti-CD28 costimulation. TLR stimulation in the absence of TCR cross-linking did not induce any T cell proliferation or CD44 expression, although it increased viability of T cells in some conditions. When TCR-stimulated T cells, with or without CD28 costimulation, were exposed to TLR agonists, both viability and CD44 expression went up while proliferation stayed largely unaffected (Supplementary Fig. 1b-e). These data suggest that any direct effects on T cells favored activation. This makes the reduction in B cell-mediated T cell activation and proliferation following B cell TLR stimulation even more notable.

These functional differences also align with the TLR-dependent changes in antigen presentation and costimulatory molecules observed in Figure 1. CpG attenuated the BCR-induced expression of CD86 and MHC class II, whereas poly(I:C) plus anti-IgM maintained prominent expression of both. LPS produced a different combination, with anti-IgM increasing CD86 but reducing MHC class II relative to LPS alone (Fig. 1h,i). CD80 did not mirror CD86, showing particularly high expression following combined poly(I:C) and LPS stimulation (Fig. 1a). Since peptide-MHC class II complexes enable antigen recognition and CD80 and CD86 provide costimulatory signals, these patterns suggest that different TLR inputs may influence cognate interactions between B cells and T cells through distinct combinations of antigen display and costimulation.

Together, these results show that TLR ligands can support B cell proliferation while limiting antigen presentation and subsequent antigen-specific T cell responses. The CpG findings reproduce the functional antagonism identified in our previous study(*10*), while the LPS results show that strong inhibition of T cell proliferation is not restricted to the TLR9 ligand. Poly(I:C) produced a distinct balance: weak direct induction of B cell proliferation, increased pHrodo-HEL fluorescence, reduced surface peptide-MHC II display, and comparatively preserved T cell proliferation. Altogether, our results demonstrate that TLRs differentially regulate antigen internalization, processing, MHC II loading, and cognate T cell interactions. TLR-dependent enhancement of one component of B cell activation therefore does not imply equivalent enhancement of antigen-presenting function.

### CpG and LPS increase nutrient uptake despite different immediate metabolic responses

We next asked whether the divergent proliferative and antigen-presenting responses were accompanied by different metabolic programs. Our earlier studies demonstrated that TLR9 promotes nutrient uptake, mitochondrial remodeling, and sustained metabolic activity in BCR-stimulated B cells(*7*). We therefore compared immediate responses to TLR stimulation with glucose and amino acid uptake, metabolic remodeling, and mitochondrial content after 24 h.

To determine the immediate effects of TLR stimulation on cellular metabolism, we seeded WT follicular B cells and added each ligand during Seahorse extracellular flux measurements. CpG rapidly increased extracellular acidification rate (ECAR), indicating increased glycolysis, whereas LPS and poly(I:C) did not produce a comparable immediate rise. CpG and LPS also increased the basal oxygen consumption rate (OCR), although less prominently, indicating a slower increase in OXPHOS than in glycolysis. After mitochondrial uncoupling, however, maximal respiration increased with CpG and LPS but not with poly(I:C). CpG also produced the largest increase in maximal ECAR (Fig. 3a-d). Thus, CpG and LPS differed in their immediate glycolytic responses even though both increased respiratory capacity.

**Figure 3.**
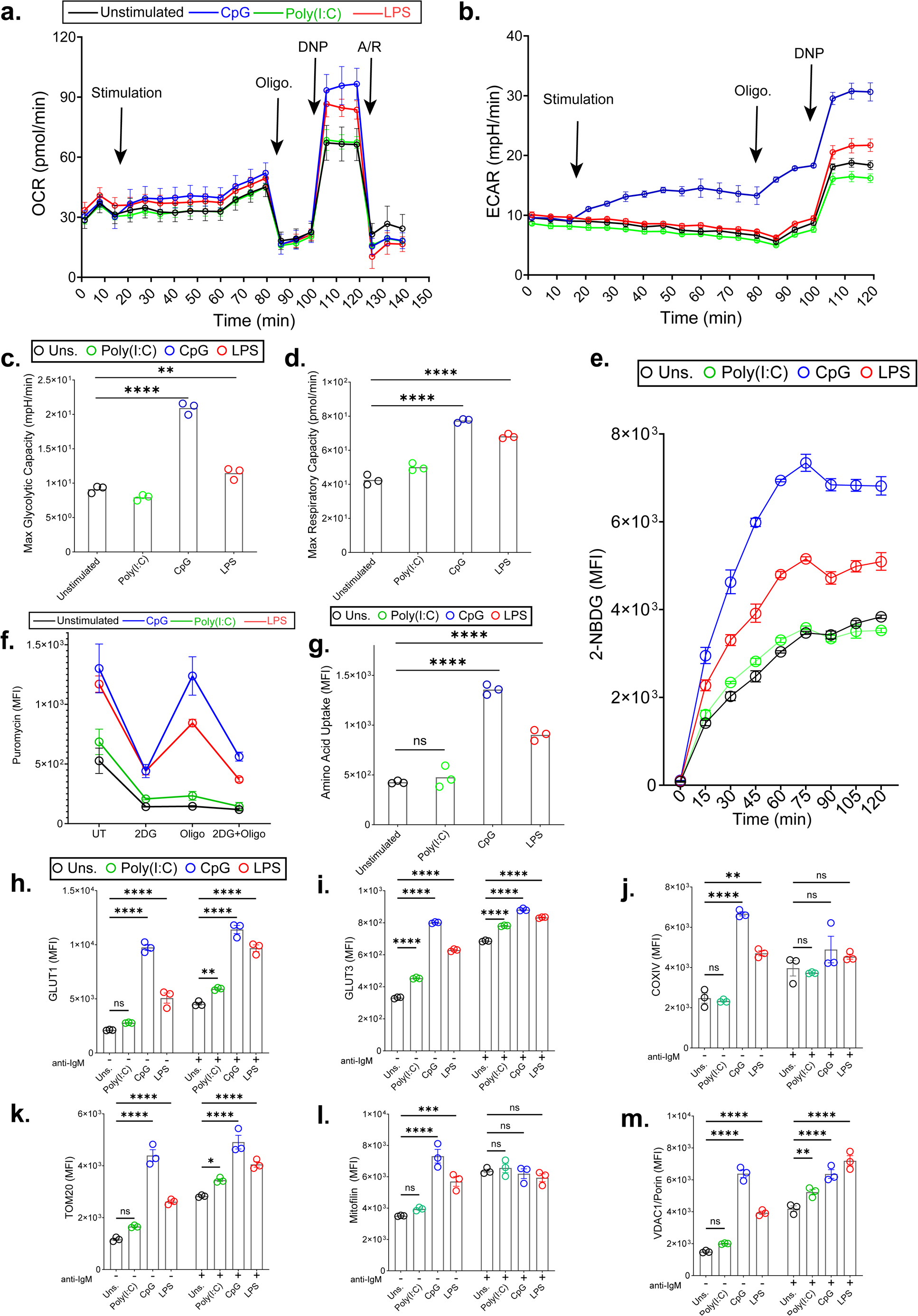
CpG and LPS support nutrient acquisition and translation despite different acute metabolic responses. WT splenic follicular B cells were stimulated with CpG (1 μM), LPS (10 μg/mL), or poly(I:C) (10 μg/mL). **a-d)** Ligands were added during extracellular flux measurements, followed by oligomycin (Oligo.), 2,4-dinitrophenol (DNP), and antimycin A plus rotenone (A/R). Oxygen consumption rate (OCR, **a**) and extracellular acidification rate (ECAR, **b**) are shown over the indicated intervals, together with maximal glycolytic capacity **(c)** and maximal respiratory capacity **(d)**. **e-g)** After 24 h of culture with individual ligands, accumulation of the fluorescent glucose analogue 2-NBDG over time **(e)**, puromycin incorporation in untreated cells (UT) or after exposure to 2-deoxyglucose (2-DG), oligomycin, or both (SCENITH, **f**), and amino acid uptake **(g)** were measured by flow cytometry. **h-m)** Following 24 h of culture with individual ligands, with or without anti-IgM (5 μg/mL), cells were stained intracellularly for GLUT1 **(h)**, GLUT3 **(i)**, COX IV **(j)**, TOM20 **(k)**, mitofilin **(l)**, and VDAC1/porin **(m)**. Values are reported as mean fluorescence intensity (MFI). In a,b,e,f, symbols indicate means and error bars show SD. In c,d,g-m, bars show means and circles represent biological replicates. Data are representative of three independent experiments. Annotations in c,d,g compare each ligand with unstimulated cells, using one-way ANOVA with Tukey’s multiple-comparisons test. Annotations in h-m compare each ligand with the no-TLR control within the same anti-IgM group. n.s., *P* > 0.05; *0.01 < P ≤ 0.05; **0.001 < *P* ≤ 0.01; ***0.0001 < P ≤ 0.001; \*\*\*\**P* ≤ 0.0001.

By 24 h, CpG and LPS, but not poly(I:C), had increased amino acid uptake, glucose uptake measured by real-time accumulation of the glucose analogue 2-NBDG, and the basal puromycin signal used in SCENITH (Fig. 3e-g). We used inhibitor responses in SCENITH to assess metabolic dependence. Oligomycin sharply reduced puromycin incorporation in unstimulated and poly(I:C)-treated cells. CpG-treated cells retained most of their signal, and LPS-treated cells retained a substantial fraction. Inhibiting glucose metabolism with 2-deoxyglucose reduced the signal in every condition. Thus, the SCENITH readout in CpG- and LPS-treated cells was less dependent on mitochondrial ATP synthesis (Fig. 3f), despite the increased maximal respiratory capacity measured with both ligands.

Intracellular staining for GLUT1 and GLUT3 after 24 h revealed a more nuanced response. CpG and LPS increased both transporters with or without anti-IgM, in line with greater real-time glucose uptake, whereas poly(I:C) consistently increased GLUT3 but significantly increased GLUT1 only in BCR-stimulated cells (Fig. 3h,i). Assays of mitochondrial mass similarly distinguished the ligands and the presence of BCR stimulation. Without anti-IgM, CpG and LPS increased the mitochondrial mass markers COX IV, VDAC1/porin, TOM20, and mitofilin, whereas poly(I:C) had little effect (Fig. 3j-m). During BCR stimulation, the additional effects of CpG and LPS were most apparent for VDAC1/porin and TOM20, while poly(I:C) produced smaller increases in these markers. This discrepancy may reflect differences in the inducible range of individual mitochondrial proteins. Anti-IgM alone may drive some markers toward their maximal expression levels, limiting further increases upon TLR stimulation, whereas others may retain a greater capacity for induction, allowing changes in mitochondrial mass to be more readily detected under these conditions.

The metabolic responses help explain why CpG and LPS, despite different immediate kinetics, both supported substantial B cell proliferation. Poly(I:C) induced more restricted remodeling. Importantly, the robust metabolic activity associated with CpG and LPS did not correspond to improved antigen-specific T cell proliferation (Fig. 2). This further separates the capacity to sustain B cell growth from the capacity to support T cell help.

### MyD88 is permissive for TLR4-driven B cell responses, whereas TRIF regulates their magnitude

LPS supported B cell growth and curtailed cognate T cell proliferation much as CpG did, even though TLR4 can recruit both MyD88 and TRIF. To determine what each adaptor contributed to the growth response, we compared wild-type (WT) follicular B cells with cells lacking either adaptor across a concentration series of intact LPS, lipid A from *Escherichia coli* or *Salmonella minnesota*, and monophosphoryl lipid A (MPLA). MPLA provided a test of whether an agonist reported to favor TRIF signaling in other settings could support these B cell functions without MyD88(*32, 33*).

All four preparations increased WT B cell viability and division at 48 h. MyD88-deficient cells gained little survival or proliferative benefit from any preparation, including MPLA. TRIF-deficient cells retained a substantial survival response, approaching WT viability with LPS, yet a smaller fraction divided with every agonist. At 20 μg/mL LPS, approximately 80% of both WT and TRIF-deficient B cells were viable, whereas approximately 72% of WT cells and 47% of TRIF-deficient cells divided (Fig. 4a,b). The WT dose responses also differed by preparation. LPS sustained the greatest division at the highest concentration. The two lipid A preparations plateaued below LPS, and the MPLA response peaked at an intermediate concentration.

**Figure 4.**
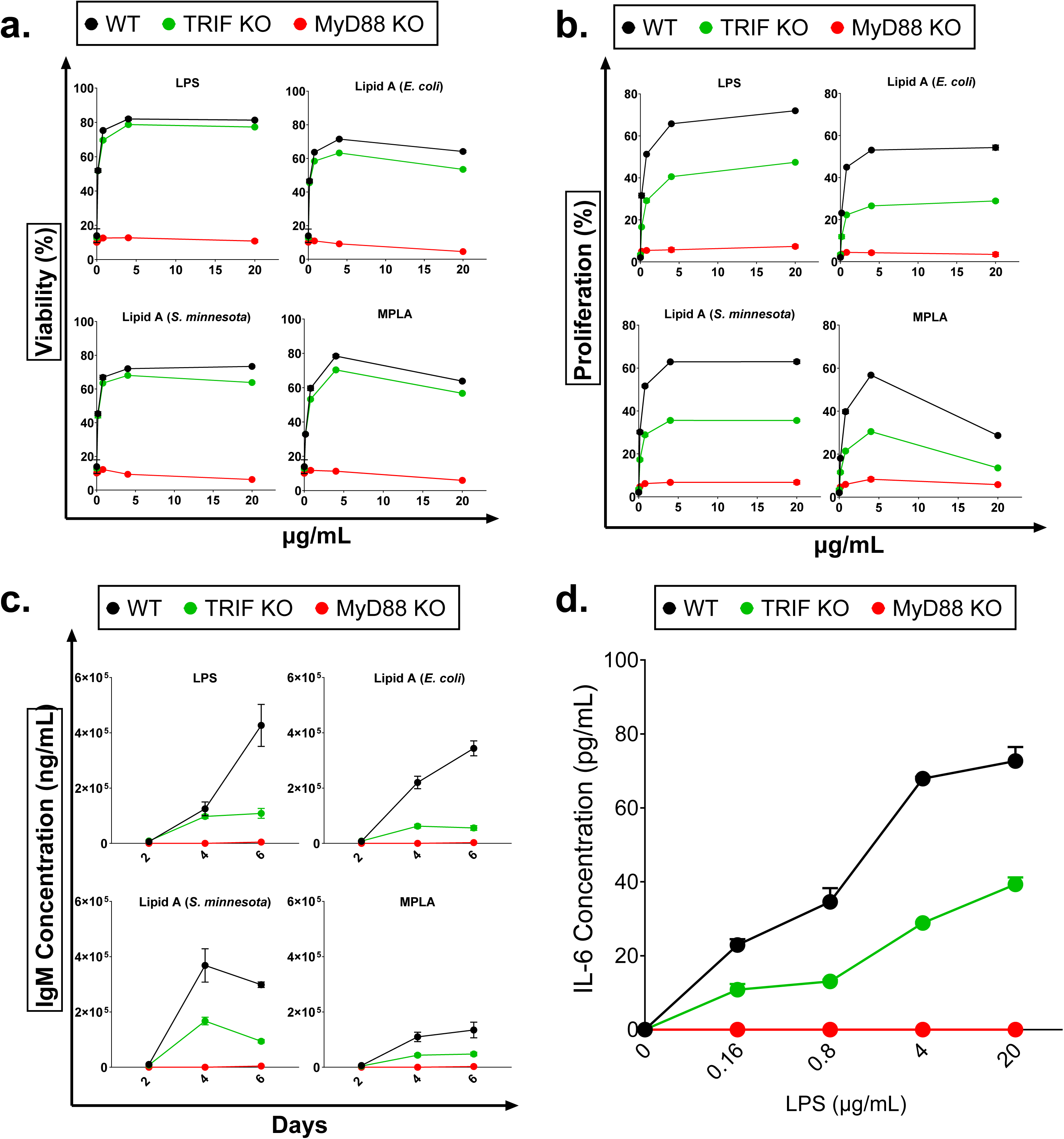
MyD88 supports viability and TRIF sustains proliferation and IgM output across TLR4 agonists. Purified splenic follicular B cells from WT (black), TRIF-deficient (green), and MyD88-deficient (red) mice were cultured with LPS, lipid A from *Escherichia coli* or *Salmonella minnesota*, or monophosphoryl lipid A (MPLA). **a,b)** Viability by LIVE/DEAD Near-IR staining (a) and proliferation by eFluor 450 dilution **(b)** were assessed at 48 h across the indicated concentration series (μg/mL). **c)** IgM concentrations in culture supernatants on days 2, 4, and 6 following stimulation with 10 μg/mL were measured by ELISA. **d)** B cells were cultured as in a and b for 20 h in the presence of different LPS concentrations. IL-6 secretion was measured using ELISA. Points show means of triplicate cultures, and error bars show SD where indicated. Data are representative of two independent experiments.

We then measured antibody output over six days. In WT cultures, IgM continued to accumulate through day 6 with LPS and *E. coli* lipid A, peaked earlier with *S. minnesota* lipid A, and remained more modest with MPLA (Fig. 4c). TRIF-deficient cultures accumulated substantially less IgM with every preparation, even under conditions where viability was largely preserved. In contrast, MyD88-deficient cultures showed no detectable IgM accumulation, even by day 6 (Fig. 4c). IL-6 secretion in response to LPS at 20 h showed a similar adaptor dependence, with no detectable response in MyD88-deficient cells and a reduced response in TRIF-deficient cells compared with WT cells (Fig. 4d). Together, these findings indicate that MyD88 is required to support efficient B cell responses to the four TLR4 agonists, whereas TRIF contributes to the magnitude of these responses, influencing the proportion of viable cells that proliferate, subsequent IgM accumulation, and LPS-induced IL-6 secretion.

### Loss of TLR adaptors diminishes aberrant B cell differentiation in unimmunized mice

The separation of viability from cell division and antibody secretion in TRIF-deficient cultures prompted us to ask whether the two adaptors also made different contributions to differentiated B cell compartments in vivo. For this purpose, we euthanized age- and sex-matched WT, TRIF KO, MyD88 KO and double-KO mice and harvested spleens, peritoneal lavage samples, and bone marrow from each animal. B cell subsets were analyzed by flow cytometry (Supplementary Figs. 2-4). In mice without deliberate immunization or infection, the proportions of total splenic B cells and naive B cells were comparable across genotypes (Fig. 5a,b; Supplementary Fig. 5). Similarly, different B cell developmental stages in bone marrow and spleen as well as B cell subpopulations in peritoneal lavage were comparable across genotypes, suggesting that B cell development was not impacted by the deficiency of TRIF and/or MyD88 signaling pathways (Supplementary Fig. 5). On the other hand, aberrant B cell differentiation, referring to isotype-switched B cells as well as memory, GC, and plasma-lineage populations detected in the absence of deliberate immunization or infection, showed a different profile. These differentiated populations were less frequent in KO spleens than in WT spleens and bone marrows (Figure 5c-h; Supplementary Fig. 5f-i). These findings are consistent with previous observations. In particular, TRIF deficiency impaired class switching and *Aicda* expression in murine B cells stimulated with lipid A plus IL-4(*27*). Likewise, another study provided evidence for a role of TLR7-MyD88 in spontaneous GC formation(*34*).

**Figure 5.**
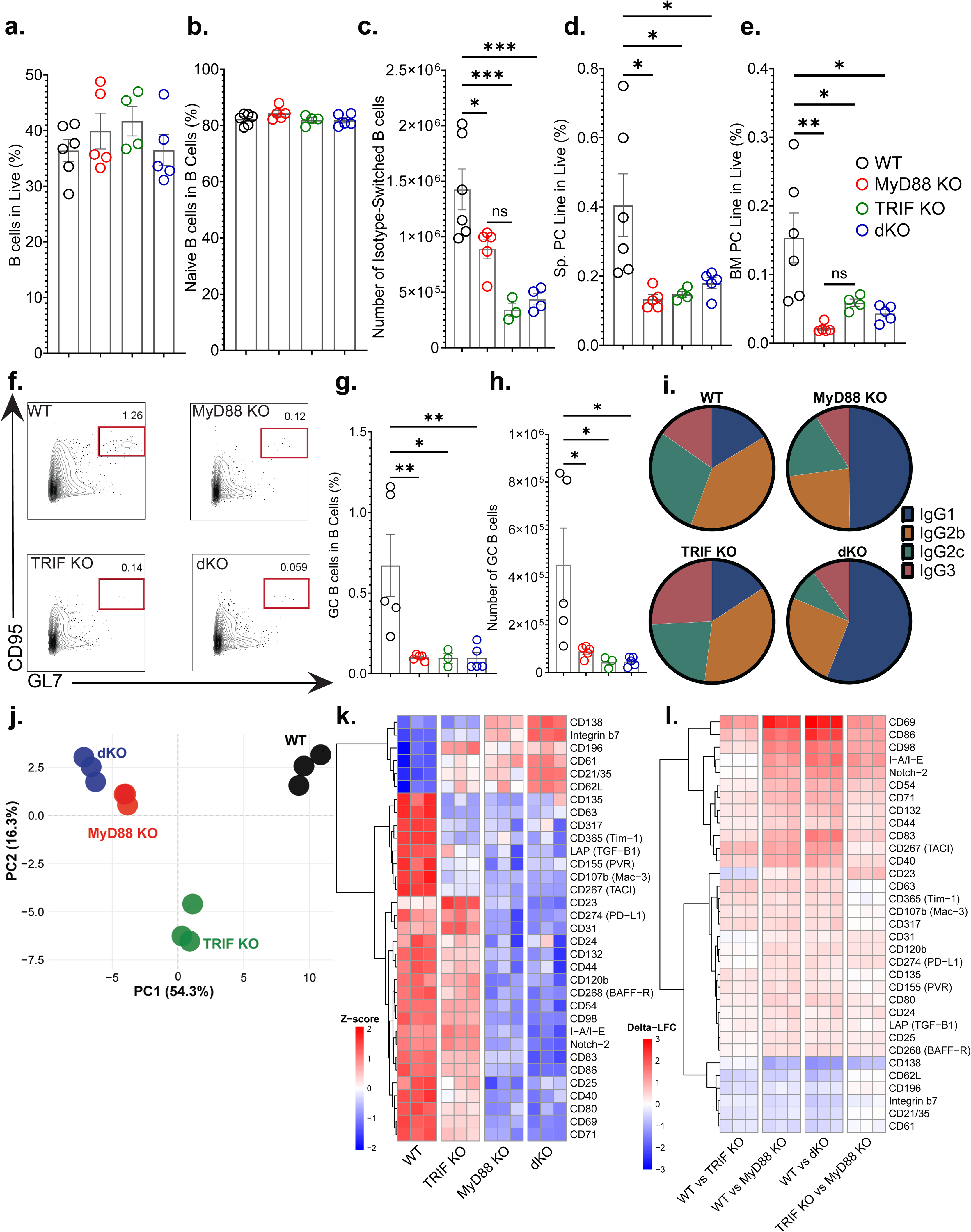
Loss of MyD88 or TRIF diminishes aberrant B cell differentiation and changes the surface response to LPS. **a-i)** Flow cytometry of spleen and bone marrow from age- and sex-matched WT, MyD88 KO, TRIF KO, and dKO mice without deliberate immunization or infection. **a)** B cells among live splenocytes. b) Naive cells among splenic B cells. **c)** Absolute numbers of splenic isotype-switched B cells. **d,e)** Plasma-lineage cells among live splenocytes **(d)** or bone marrow cells **(e)**. **f-h)** Representative CD95⁺GL7⁺ GC gates (f), GC frequencies among splenic B cells **(g)**, and absolute numbers of splenic GC B cells **(h)**. **i)** Representative IgG subclass composition of switched GC B cells. Additional subset analyses are shown in Supplementary Fig. 5. In a-e, g, and h, circles represent mice and bars show means ± SEM. Genotypes were compared by one-way ANOVA with Tukey’s test. ns, P > 0.05; *0.01 < P ≤ 0.05; **0.001 < P ≤ 0.01; ***0.0001 < P ≤ 0.001. **j-l)** Purified follicular B cells were cultured with or without LPS (10 μg/mL) for 24 h and surface-marker expression was measured by fluorescent barcoding and flow cytometry. All surface-marker measurements were normalized to their matched isotype controls. **j)** Principal components of the surface response to LPS. PCA used log fold changes (LFCs) for all markers relative to genotype-matched unstimulated controls. Each point represents a replicate (WT in black, MyD88 KO in red, TRIF KO in green, and dKO in blue). Axis percentages indicate variance explained. k) Clustered heatmap of LPS responses normalized to unstimulated cells of the same genotype and displayed as marker-wise Z scores. **l)** Markers were filtered using |LFC| > 0.3 and displayed as differences in LFC (ΔLFC, first genotype minus second). Positive values indicate a higher LFC in the first genotype. Results in j-l are representative of two independent experiments performed in triplicate.

In-depth analysis of the pattern of isotype switching in these aberrantly differentiated B cells showed adaptor-specific differences. MyD88 KO and dKO mice showed a larger relative IgG1 fraction, accompanied by a smaller relative IgG2c fraction, than WT mice within the remaining aberrant GC compartment (Fig. 5i, Supplementary Fig. 5i). TRIF KO mice did not show the same IgG1-dominant profile. In an antigen-driven model, B cell-restricted MyD88 deficiency markedly impaired IgG2c responses while largely preserving IgG1(*35*), providing a relevant precedent for the observed redistribution.

To compare LPS-induced phenotypes within a defined B cell subset, we isolated splenic follicular B cells and cultured them with or without 10 µg/mL LPS for 24 h before barcoding and surface-marker analysis. PCA resolved distinct genotype-associated profiles, with PC1 and PC2 accounting for 54.3% and 16.3% of the variation, respectively. MyD88 KO and dKO cells occupied neighboring positions, whereas TRIF KO cells were distinguished from both these groups and WT cells (Fig. 5j). Hierarchical clustering of responses normalized to the unstimulated control of each genotype similarly grouped MyD88 KO and dKO cells together (Fig. 5k).

The normalized response profiles showed relatively higher values in WT and TRIF KO cells than in MyD88 KO and dKO cells for a group of activation-associated markers that included CD40, CD86, I-A/I-E, CD71, and CD98 (Fig. 5k). However, TRIF KO cells did not simply reproduce the WT pattern at lower amplitude. Other marker groups distinguished TRIF KO from WT cells, including relatively higher responses for CD23, CD31, and CD11a/CD18. Pairwise comparisons of LPS-stimulated B cells further revealed a coordinated shift in surface phenotype, with WT cells exhibiting higher expression of activation-associated molecules, most prominently CD69, CD86, CD98, and I-A/I-E, alongside increased expression of CD71, CD54, and CD40. Conversely, CD62L, CD21/35, and several adhesion- and trafficking-associated molecules showed lower expression in WT cells (Fig. 5l). These differences were generally more pronounced in comparisons involving MyD88-deficient cells than TRIF-deficient cells.

Together, these findings show that loss of MyD88 and/or TRIF diminishes aberrant B cell differentiation in unimmunized and uninfected mice despite broadly preserved total and naive B cell frequencies. In LPS-stimulated follicular B cells, MyD88 deficiency broadly attenuated the activation-associated phenotype, whereas TRIF deficiency produced a distinct, more selective pattern of changes. One possibility is that continuous, low-level exposure to microbiota-derived or other endogenous TLR ligands contributes to the differentiated B cell populations observed in otherwise unimmunized mice.

### A broad MyD88-dependent transcriptional response contains a highly TRIF-sensitive interferon program

Our phenotypic analyses suggested that MyD88 and TRIF do more than transmit interchangeable signals downstream of TLR4. We therefore asked how each adaptor contributes to the transcriptional transition initiated by LPS in follicular B cells. We isolated naïve splenic follicular B cells from WT, MyD88 KO, TRIF KO, and double-KO mice and stimulated them with LPS for 4 h. Unstimulated WT cells incubated for the same duration served as a control. Following incubation, we defined the transcriptional changes associated with normal LPS activation using RNA sequencing. At 4 h, LPS changed the expression of 2,188 genes in WT follicular B cells relative to unstimulated WT controls. Some of the largest increases occurred among antiviral genes. *Cxcl10* and *Rsad2* rose by 7.77 and 7.05 log₂ units, respectively, exceeding even the strong increases in *Nfkbiz* (+5.91) and *Il6* (+4.49) (Fig. 6a-c). Deleting MyD88 displaced the LPS-treated transcriptome broadly along PC1. TRIF-deficient cells were closer to stimulated WT cells along that axis but separated along PC2. Among the 3,777 transcripts that differed between LPS-treated MyD88 KO and WT cells, lower *Nfkbiz*, *Il6* and *Tnf* expression accompanied lower expression of genes involved in mitochondrial protein import, respiration, and ribosome biogenesis. A second set changed in the opposite direction. *S1pr1*, *Ciita* and *Marchf1* normally fell after LPS exposure in WT cells but were relatively abundant in MyD88 KO cells. MARCH1 regulates MHC-II turnover in splenic B cells, making this a plausible point of contact with antigen presentation(*36, 37*). These changes suggest that MyD88 contributes both to the acquisition of a new biosynthetic program and to the loss of features of the resting state (Supplementary Figs. 6-8).

**Figure 6.**
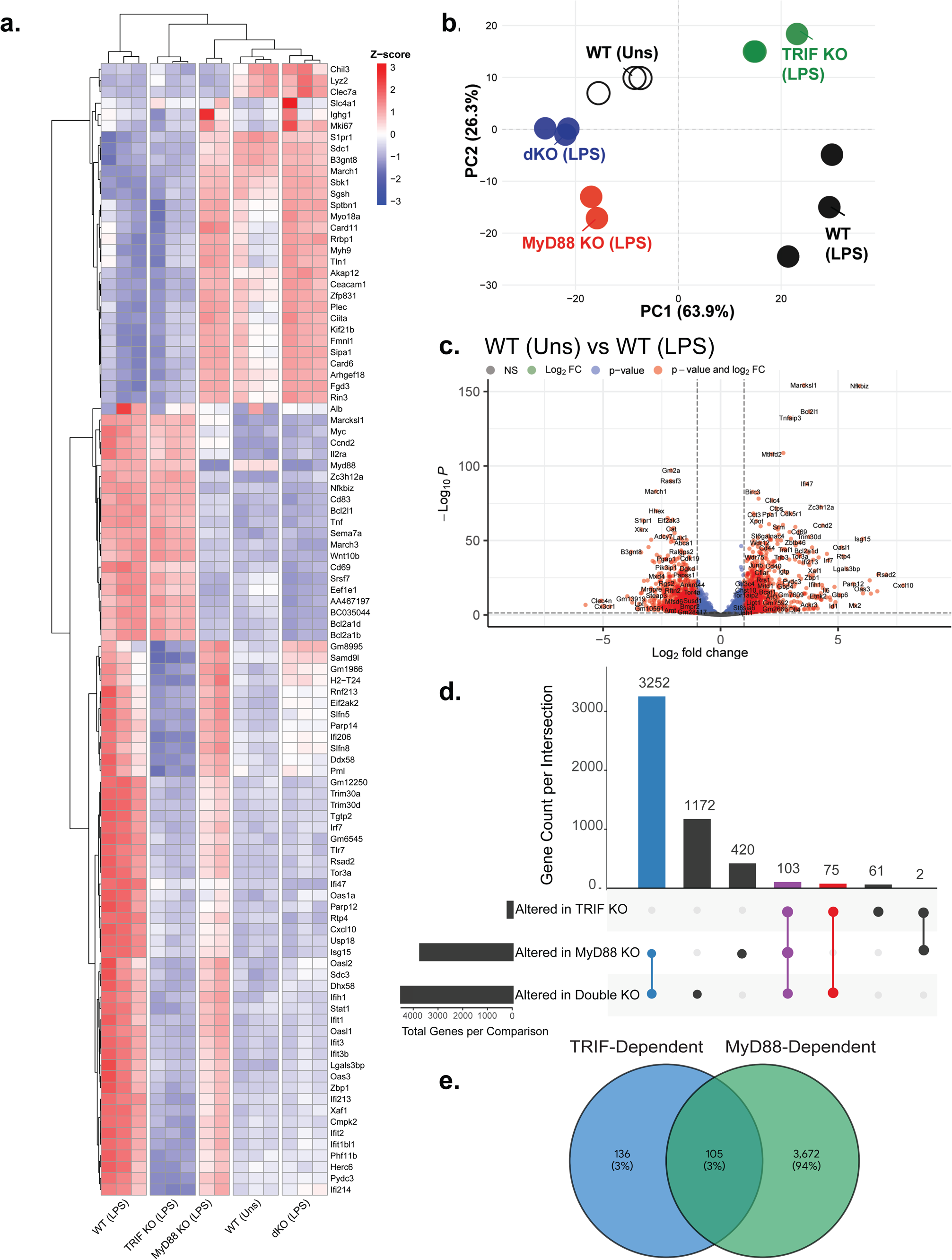
Loss of MyD88 broadly alters early LPS-associated transcription, whereas TRIF loss concentrates its effect on interferon-responsive genes. Bulk RNA sequencing of WT, MyD88 KO, TRIF KO, and dKO splenic follicular B cells after 4 h of LPS (10 μg/mL), with an unstimulated WT reference. Three biological replicates were analyzed per group, except MyD88 KO (two samples passed RNA quality control). a) The 100 most variable genes across all five groups were hierarchically clustered and displayed as gene-wise Z scores. **b)** Principal-component analysis of variance-stabilized counts for all genes. Each point represents a biological replicate. Open black circles denote unstimulated WT samples. Filled circles denote LPS-treated WT (black), TRIF KO (green), MyD88 KO (red), and dKO (blue) samples. PC1 and PC2 explain 63.9% and 26.3% of the variance, respectively. **c)** Volcano plot of 16,870 genes for LPS-treated relative to unstimulated WT cells. Positive log₂ fold change indicates higher abundance after LPS. **d)** UpSet plot of differentially expressed genes in each LPS-treated knockout relative to LPS-treated WT cells. Horizontal bars denote contrast totals. Vertical bars denote mutually exclusive intersections identified by the connected dots. Colored bars highlight genes shared by MyD88 KO and dKO only (blue, 3,252), TRIF KO and dKO only (red, 75), or all three knockouts (purple, 103). **e)** Overlap between single-knockout gene sets irrespective of dKO membership. Genes met both |log₂ fold change| > 1 and Benjamini-Hochberg-adjusted P < 0.05. Set membership denotes a difference between the specified groups in either direction. Supplementary Fig. 6 shows all ten pairwise contrasts; Supplementary Document 1 includes gene-level results and intersections.

Only 241 transcripts distinguished LPS-treated TRIF KO from WT cells, but 222 were lower in the knockout. The largest losses included *Ifit1* (−7.51 log₂ units), *Rsad2* (−6.83) and *Cxcl10* (−6.15), with antiviral and interferon responses dominating the enrichment analysis. Of these 241 genes, 169 also passed both expression thresholds in the WT LPS response. All 169 changed in the opposite direction in the knockout-versus-stimulated-WT contrast, including 154 that normally increased with LPS. The smaller TRIF-sensitive set thus captured a particularly strong inducible component of the response. The two adaptors also converged on individual genes. *Cxcl10* expression fell by 2.23 log₂ units without MyD88, 6.15 without TRIF and 7.52 without both (Fig. 6d,e, Supplementary Document 1). Direct comparison of double and single knockouts likewise revealed a residual TRIF contribution to *Ifit1* and *Rsad2* in MyD88-deficient cells, whereas further loss of MyD88 in TRIF-deficient cells broadly affected inflammatory and metabolic genes.

In the double knockout, 4,602 genes differed from LPS-treated WT cells. Of these, 1,172 genes crossed the differential-expression threshold only in the dKO. Most (726) were higher in dKO than in LPS-treated WT cells, and only 296 of the 1,172 also met the threshold for an LPS response in WT cells. This group could include responses that either adaptor helps sustain or repress.

### LPS requires MyD88 to relieve BCR-induced calcium accumulation and mitochondrial stress

In our earlier study, BCR or TLR9 stimulation increased *Hk2* expression and favored the phosphatases that activate pyruvate dehydrogenase over the kinases that inhibit it(*7*). LPS elicited a similar pattern at 4 h. *Hk2* rose approximately sevenfold and *Pdk2* fell fourfold in WT cells. *Cpt1a*, which encodes the enzyme required for mitochondrial import of long-chain fatty acids, fell almost sixfold. Together with changes in other glycolytic and fatty acid metabolism genes, these findings suggest a transcriptional shift favoring glucose utilization over fatty acid oxidation, consistent with the increased glycolytic dependence observed by SCENITH at 24 h (Fig. 3f). The metabolic expression profile was similar in LPS-treated WT and TRIF KO cells and shifted toward that of unstimulated WT cells in MyD88 KO and dKO cells (Fig. 7a,b).

**Figure 7.**
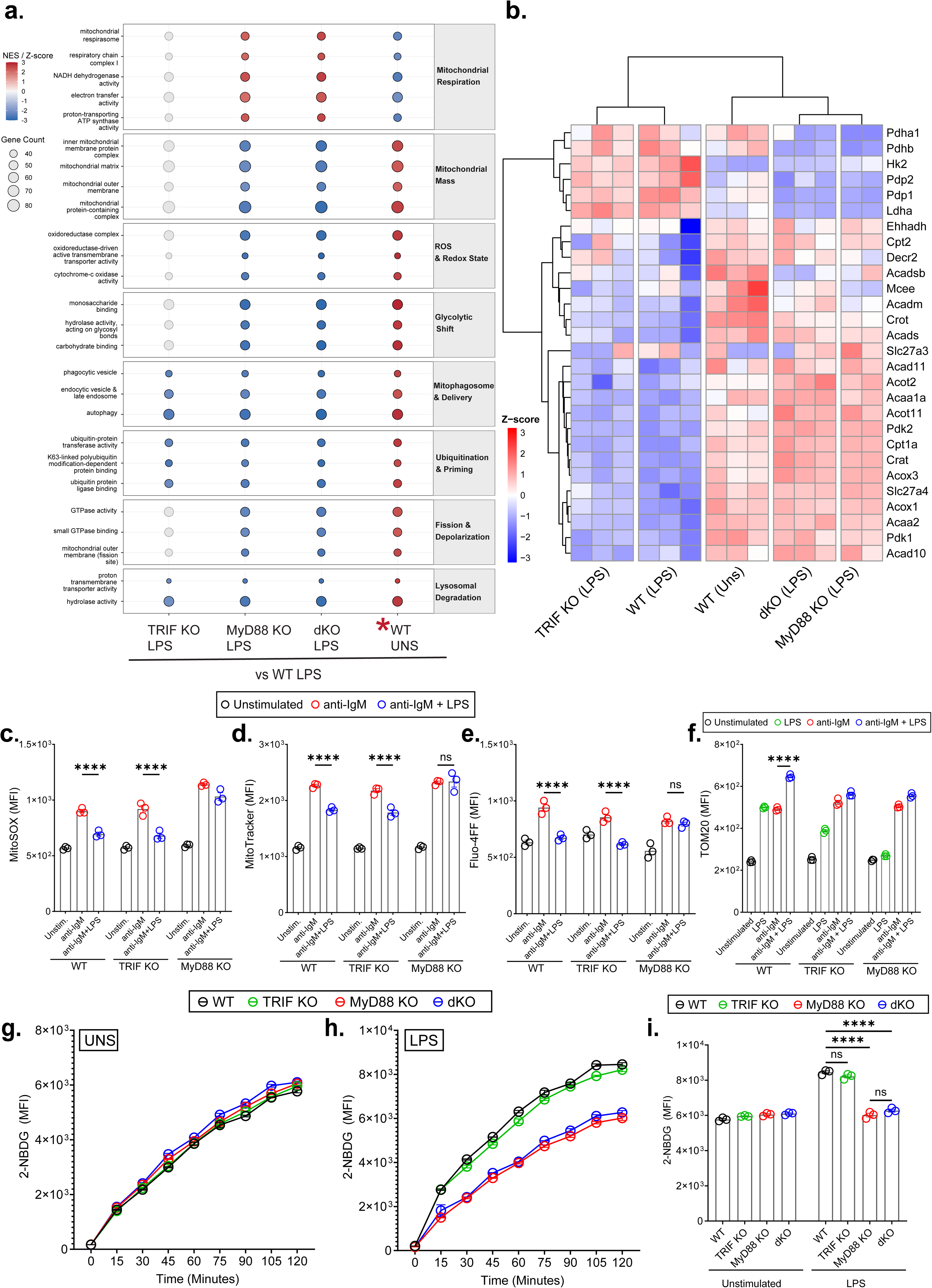
MyD88 mediates LPS protection against BCR-associated mitochondrial stress and supports glucose analogue uptake. **a,b)** RNA-seq conditions as in Fig. 6. **a)** Selected Gene Ontology terms related to mitochondrial functions, carbohydrate metabolism and organelle turnover are grouped by function across four pairwise contrasts (TRIF KO LPS vs. WT LPS, MyD88 KO LPS vs. WT LPS, dKO LPS vs. WT LPS, and WT LPS vs. WT unstimulated). Circle size denotes gene counts mapped to each term. Red and blue indicate positive and negative normalized enrichment scores (NES; calculated via Gene Set Enrichment Analysis on ranked differentially expressed genes), respectively. Color intensity indicates score magnitude (clamped from −3 to +3). Gray circles indicate P > 0.05. The first three columns show enrichment in each LPS-treated KO relative to LPS-treated WT, whereas the asterisk (*) marks the reversed contrast direction (LPS-treated WT relative to unstimulated WT). Supplementary Figs. 7 and 8 show enriched biological process and molecular function terms, respectively, for differentially expressed genes in each contrast (|log₂ fold change| > 1 and adjusted P < 0.05). **b)** Expression of 28 glucose- and fatty acid-metabolism genes, shown as gene-wise Z scores of variance-stabilized counts. Red and blue indicate expression above and below each gene’s mean across samples, respectively. Genes and experimental groups were hierarchically clustered. Each column represents a biological replicate. **c-f)** WT, TRIF KO, and MyD88 KO follicular B cells were cultured for 24 h with anti-IgM (5 μg/mL) alone or with LPS (10 μg/mL), with medium-only controls. **c-e)** Flow cytometric mean fluorescence intensity (MFI) of MitoSOX Red (c), MitoTracker Green (d) and the intracellular calcium indicator Fluo-4FF AM (e) in live cells. In this assay, increased MitoTracker Green staining accompanies BCR-induced mitochondrial dysfunction(*7*). **f)** Intracellular staining for the mitochondrial mass indicator TOM20. LPS alone was also included. **g-i)** Cells of all four genotypes were cultured for 24 h in medium (g) or with LPS (h) before measuring 2-NBDG fluorescence every 15 min. **i)** MFI at 120 min. Bars or points and error bars show means ± SD where displayed. In c-f and i, individual circles represent replicates. Data are representative of three independent experiments. Brackets compare anti-IgM with anti-IgM plus LPS within genotype (c-f) or the indicated LPS-treated genotypes (i); two-way ANOVA with Tukey’s multiple-comparisons test. ns, *P* > 0.05; **0.001 < *P* ≤ 0.01, ***0.0001 < *P* ≤ 0.001, \*\*\*\**P* ≤ 0.0001.

We next tested whether MyD88 was required for LPS to protect BCR-stimulated cells from mitochondrial stress. Anti-IgM alone elevated intracellular calcium, MitoSOX and MitoTracker Green staining at 24 h, a combination previously associated with mitochondrial dysfunction(*7*). LPS, but not Poly(I:C) blunted all three signals in WT B cells (Fig. 7c-e; Supplementary Fig. 9a-c). TRIF KO B cells showed a pattern similar to that of WT cells. However, without MyD88, LPS failed to prevent BCR-induced mitochondrial dysfunction (Fig. 7c-e). Similarly, LPS increased the mitochondrial mass marker TOM20 in WT and, to a lesser extent, in TRIF KO cells, but not in MyD88 KO (Fig. 7f). This is in line with the permissive effect of MyD88 and regulatory effect of TRIF signaling observed in Fig. 4. Finally, we examined glucose analogue uptake in cells of all four genotypes following 24 h of culture with or without LPS. Unstimulated cells accumulated 2-NBDG at comparable rates across genotypes. LPS increased 2-NBDG accumulation in WT and TRIF KO cells but had little effect in MyD88 KO or dKO cells (Fig. 7g–i).

### TLR-induced type I interferon acts back on antigen-engaged B cells

Having established that TLR stimulation produces distinct patterns of B cell activation, we next asked whether cytokines released downstream of these pathways could, in turn, influence the responding B cells. This was particularly relevant because our earlier experiments revealed substantial differences in cytokine secretion among TLR ligands, while transcriptomic analyses identified an antiviral response associated with TRIF signaling. We therefore focused on two potential sources of feedback: IL-6, which was prominently produced following MyD88-dependent stimulation, and type I interferons, whose production is commonly associated with TRIF-dependent antiviral signaling.

We first examined IFN-β secretion by WT follicular B cells following individual or combined TLR stimulation, with or without BCR engagement. Poly(I:C) induced modest but detectable IFN-β secretion, whereas CpG and LPS, either individually or together, produced little to no detectable IFN-β under these conditions (Fig. 8a). However, combining poly(I:C) with CpG increased IFN-β concentrations from approximately 3-4 pg/mL to nearly 19 pg/mL, while the combination with LPS produced an intermediate response of approximately 10 pg/mL. Adding all three ligands did not further increase IFN-β secretion beyond that observed with poly(I:C) and CpG. Anti-IgM also enhanced IFN-β secretion in response to poly(I:C) alone and, to a lesser extent, poly(I:C) plus LPS, but had little additional effect on the stronger responses elicited by CpG-containing combinations. Thus, although CpG and LPS were insufficient to induce detectable IFN-β on their own, both could augment its production in the presence of a TRIF-activating stimulus. Moreover, this augmentation was not uniformly enhanced by simultaneous BCR engagement.

**Figure 8.**
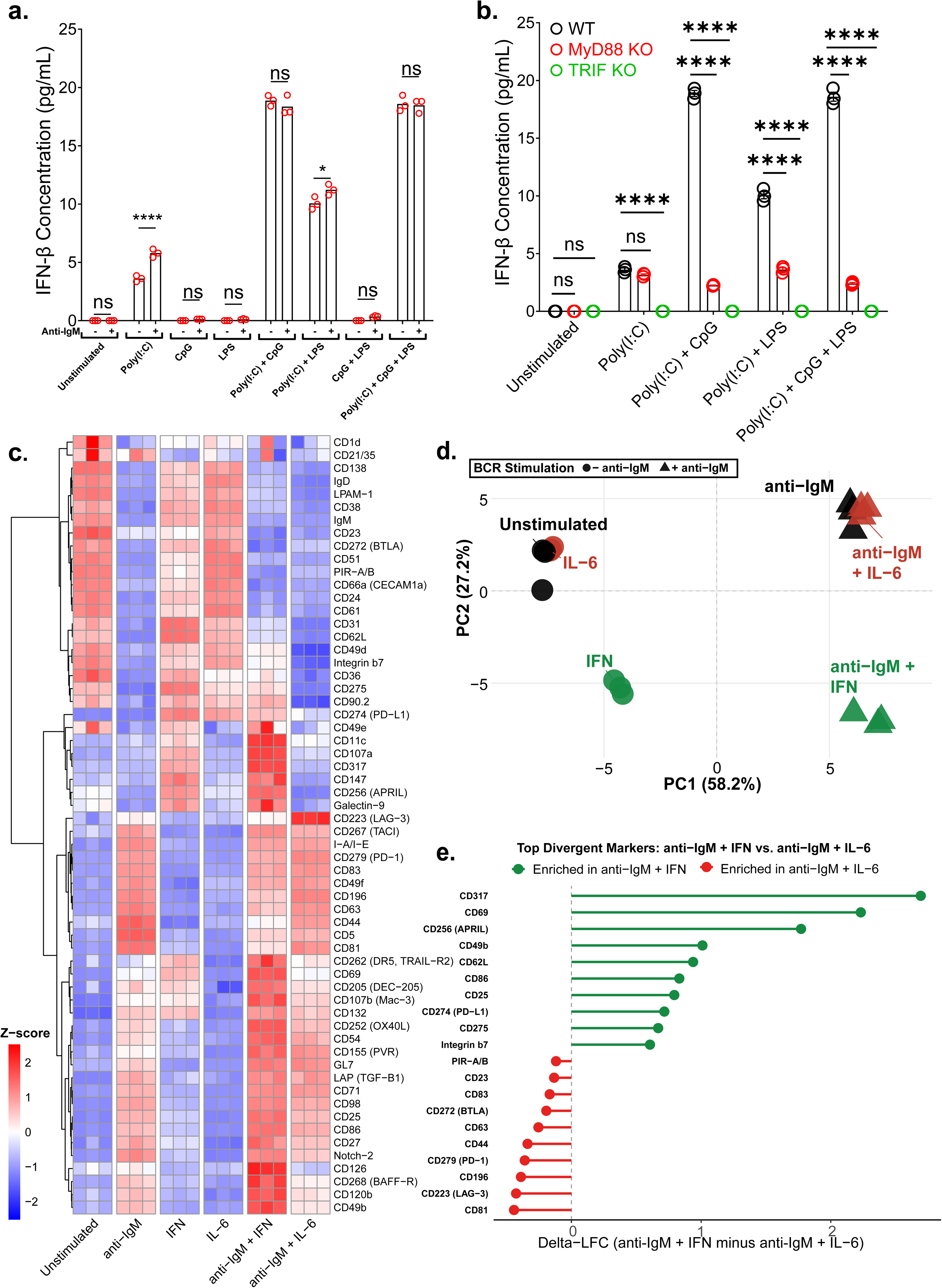
MyD88 amplifies TRIF-dependent IFN-β release, and exogenous type I interferon changes the surface phenotype of follicular B cells. **a,b)** IFN-β measured by ELISA in culture supernatants at 20 h. **a)** WT follicular B cells received CpG (1 μM), poly(I:C) (10 μg/mL) or LPS (10 μg/mL), individually or in the combinations indicated, with or without anti-IgM (5 μg/mL). **b)** WT, MyD88 KO, and TRIF KO cells received poly(I:C) with or without CpG and/or LPS. Bars represent means and circles represent replicate cultures. Lines compare conditions with and without anti-IgM (a) or the indicated genotypes (b). Two-way ANOVA with Tukey’s multiple-comparisons test. ns, *P* > 0.05; *0.01 < *P* ≤ 0.05, \*\*\*\**P* ≤ 0.0001. **c-e)** WT B cells were cultured in medium, IFN-α/β (400 U/mL) or IL-6 (5 ng/mL), with or without anti-IgM, for 24 h. Surface-marker measurements were normalized to matched isotype controls. Log fold changes (LFCs) were calculated relative to unstimulated controls. **c)** Clustered heatmap of surface-marker expression, shown as marker-wise Z scores for markers passing the |LFC| > 0.3 filter; three samples per condition. **d)** Principal components of the same profiles using all measured surface markers. Circles denote cultures without anti-IgM and triangles denote cultures with anti-IgM. Black indicates no added cytokine, green indicates IFN, and red indicates IL-6. Axis percentages indicate variance explained. **e)** The 10 most positive and 10 most negative differences in log fold-change responses (ΔLFC) among markers passing the |LFC| > 0.3 filter, calculated as LFC(anti-IgM + IFN) − LFC(anti-IgM + IL-6). Positive values indicate higher LFCs in the IFN condition (green), and negative values indicate higher LFCs in the IL-6 condition (red). Data in a-e are representative of at least two independent experiments.

To resolve the contributions of MyD88 and TRIF to this response, we measured IFN-β secretion from WT, MyD88-deficient, and TRIF-deficient follicular B cells (Fig. 8b). TRIF deficiency essentially abolished IFN-β secretion across all tested conditions, including those containing CpG or LPS. In contrast, MyD88 deficiency had little effect on the modest response to poly(I:C) alone but substantially reduced the enhanced secretion observed when poly(I:C) was combined with CpG, LPS, or both. Interestingly, this revealed a reversal of the adaptor hierarchy observed for TLR4-driven B cell responses (Fig. 4). Whereas MyD88 was permissive and TRIF regulated response magnitude in those experiments, TRIF was permissive for IFN-β production, with MyD88 regulating the magnitude of its amplification during combined TLR stimulation. The strong potentiation by CpG, despite its inability to independently elicit IFN-β secretion, further illustrates how distinct TLR pathways cooperate to regulate a common functional output.

We then asked whether cytokines produced through these pathways could themselves alter the B cell surface phenotype. WT follicular B cells were cultured for 24 h with an IFN-α/β cocktail or IL-6, alone or together with anti-IgM, and subjected to multiplexed surface-marker profiling (Fig. 8c). IFN alone increased the relative expression of several antiviral and immunoregulatory molecules, including CD317, PD-L1, CD147, and galectin-9. When combined with anti-IgM, IFN produced a broader activation-associated phenotype, with prominent expression of CD69, CD86, CD25, CD71, and CD98, alongside the IFN-responsive markers. In contrast, IL-6 produced relatively limited changes in the overall phenotype, even during BCR engagement.

Principal component analysis reinforced this distinction (Fig. 8d). PC1, accounting for 58.2% of the variance, primarily separated BCR-stimulated from unstimulated cells, whereas PC2, accounting for 27.2%, distinguished IFN-exposed cells. Accordingly, anti-IgM plus IFN formed a distinct cluster, while anti-IgM plus IL-6 remained close to anti-IgM alone. Direct comparison of these conditions revealed the largest IFN-favored differences in CD317 and CD69, followed by CD256 (APRIL), CD86, CD25, and PD-L1, whereas CD81, LAG-3, CCR6, and PD-1 were relatively more prominent with IL-6 (Fig. 8e). Beyond these differences in response magnitude, interaction analysis revealed that BCR and IFN signaling could cooperate or oppose one another depending on the marker. CD317, CD256 (APRIL), and CD1d showed positive interaction scores, whereas PD-L1 and CD81 exhibited subadditive responses (Supplementary Fig. 9e). Notably, the effect of IFN on CD256 was more pronounced during BCR engagement than in resting cells (Supplementary Fig. 9f). Together, these findings demonstrate that type I IFN selectively reshapes the BCR-associated surface phenotype through both cooperative and subadditive interactions, rather than uniformly amplifying B cell activation.

We next revisited our early LPS-induced transcriptional dataset to place these observations within the broader MyD88- and TRIF-dependent responses. Gene Ontology biological-process analysis revealed that MyD88 deficiency predominantly affected B cell activation, inflammatory responses, and biosynthetic programs, whereas TRIF deficiency particularly affected antiviral pathways, including responses to viruses and IFN-β (Supplementary Fig. 7e–g). Complementary molecular-function analysis identified broader signaling and ribosome-associated functions in the MyD88 comparison, whereas double-stranded RNA-binding and ubiquitin-related activities were prominent in the TRIF comparison (Supplementary Fig. 8e–g). A comparative pathway analysis further illustrated this distinction and showed that combined loss of MyD88 and TRIF affected both groups of pathways (Supplementary Fig. 9d). These transcriptional patterns are consistent with the distinct adaptor contributions observed in our IFN-β secretion experiments. Importantly, the TRIF-sensitive antiviral transcriptional response following LPS stimulation was not accompanied by appreciable IFN-β secretion at the sampled time point. Likewise, although exogenous type I IFN altered the B cell surface phenotype, these experiments did not establish whether endogenous IFN signaling mediated the changes observed following TLR stimulation. We therefore examined the contribution of IFNAR signaling directly.

Having demonstrated that poly(I:C) induces IFN-β secretion, particularly when combined with additional TLR stimulation, and that exogenous type I IFN modifies the B cell surface phenotype (Fig. 8), we next investigated whether these responses are mechanistically linked. We first measured IFN-β accumulation in WT and IFNAR-deficient B cell cultures after 6 and 24 h of stimulation (Fig. 9a,b). At 6 h, poly(I:C) induced detectable IFN-β in WT cultures, which increased further upon addition of LPS. Surprisingly, IFNAR-deficient cultures accumulated significantly more IFN-β under both conditions, reaching approximately 10 pg/mL with poly(I:C) alone and 20 pg/mL with poly(I:C) plus LPS (Fig. 9a). By 24 h, extracellular IFN-β concentrations had declined in both genotypes, but remained significantly higher in IFNAR-deficient cultures, particularly following combined poly(I:C) and LPS stimulation (Fig. 9b). These findings are consistent with the established receptor-mediated internalization and degradation of IFN-β(*38–40*), suggesting that IFNAR-mediated ligand capture may influence extracellular IFN-β availability.

**Figure 9.**
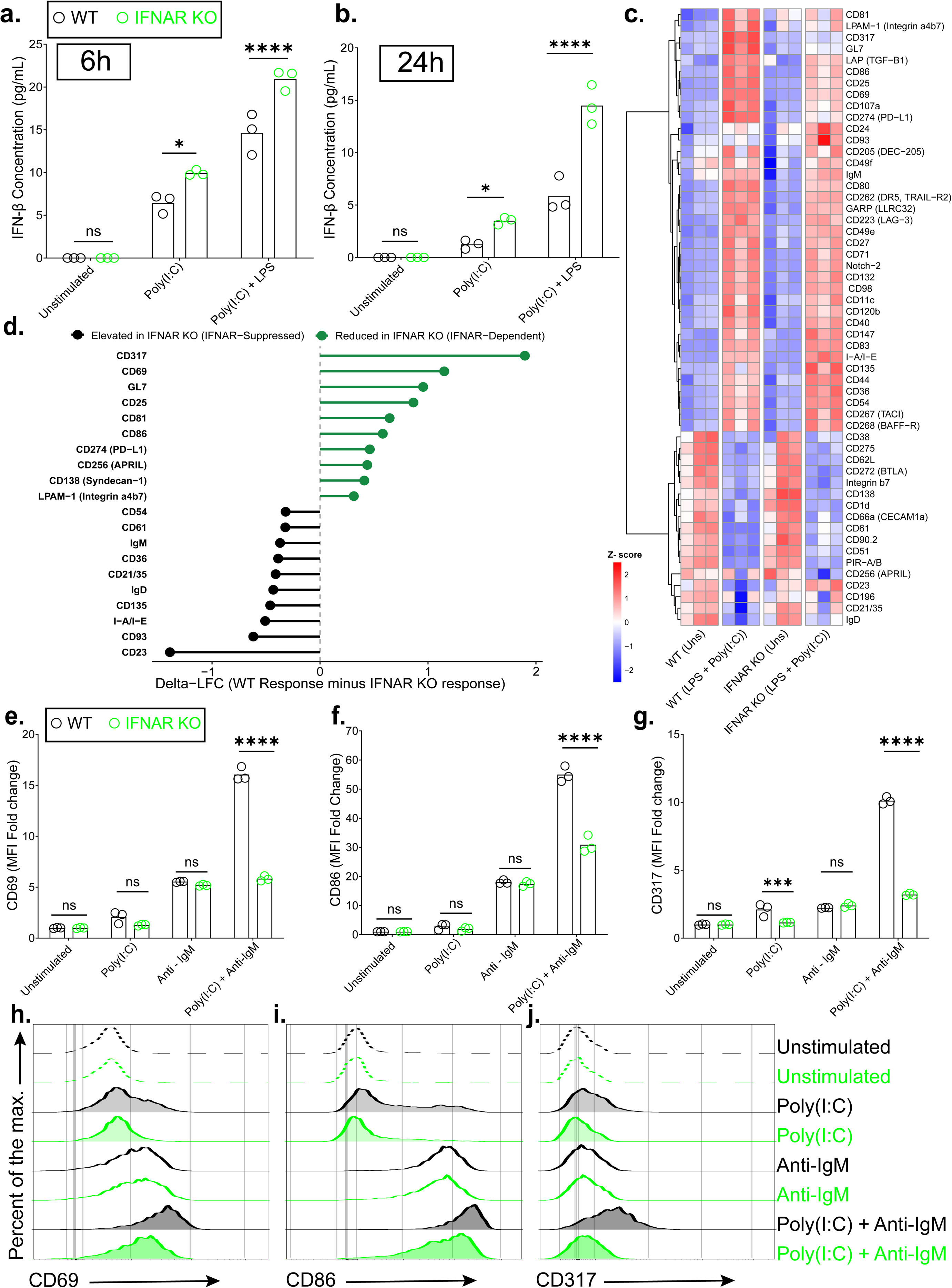
IFNAR contributes to surface responses to combined TLR stimulation and BCR-poly(I:C) costimulation. **a,b)** IFN-β in supernatants of WT and IFNAR-deficient follicular B cells cultured in medium or with poly(I:C) (10 μg/mL), alone or with LPS (10 μg/mL), for 6 h **(a)** or 24 h **(b)**. **c,d) S**urface-marker profiling of WT and IFNAR-deficient follicular B cells cultured for 24 h in medium or with LPS (10 μg/mL) plus poly(I:C) (10 μg/mL), without anti-IgM. Marker expression was normalized to matched isotype controls. Log fold changes (LFCs) were calculated as the difference between stimulated and unstimulated cells of the same genotype. **c)** Clustered heatmap of markers with |LFC| > 0.3 in at least one genotype shown as marker-wise Z scores. **d)** The 10 most positive and 10 most negative differences in group mean log fold-change responses (ΔLFC), among the markers in c, calculated as the WT response minus the IFNAR-deficient response. Positive values indicate a higher LFC in WT cells (green), and negative values indicate a higher LFC in IFNAR-deficient cells (black). **e-g)** CD69 **(e)**, CD86 **(f)** and CD317 **(g)** surface MFI relative to unstimulated controls at 24 h after poly(I:C), anti-IgM (5 μg/mL) or both. **h-j)** Corresponding representative CD69 **(h)**, CD86 **(i)** and CD317 **(j)** histograms. In a,b,e-j, black denotes WT and green denotes IFNAR-deficient cells. In a,b,e-g, bars show means and circles represent biological replicates (n = 3 per group). Data in a,b,e-j are representative of two independent experiments. Genotypes were compared within conditions in a,b,e-g by two-way ANOVA with Tukey’s multiple-comparisons test. ns, *P* > 0.05; *0.01 < *P* ≤ 0.05, ***0.0001 < *P* ≤ 0.001, \*\*\*\**P* ≤ 0.0001.

We next asked whether IFN secreted following TLR3 stimulation acts back on B cells through IFNAR to regulate their surface phenotype. Surface profiling following combined LPS and poly(I:C) stimulation, without anti-IgM, revealed marker-specific differences between WT and IFNAR-deficient B cells (Fig. 9c,d). IFNAR deficiency markedly diminished CD69 and CD317 induction and partially reduced CD86 induction following combined poly(I:C) and anti-IgM stimulation, while responses to anti-IgM alone remained largely intact (Fig. 9e–j). Together, these findings support a type I IFN feedback mechanism through which TLR3-induced interferon contributes to the B cell surface activation program, particularly during simultaneous BCR engagement.

## Discussion

A second signal is often understood as permission for an antigen-engaged B cell to proceed. Our findings suggest that this permission is divisible. The requirements for avoiding death, expanding, producing antibody, and competing for cognate T cell help need not be satisfied together. This raises an important possibility at the level of the responding repertoire: an innate stimulus could change which clones persist long enough to compete, while independently changing their capacity to receive the selective signals that determine subsequent differentiation. Even a modest change in the efficiency of those encounters could matter in germinal centers, where access to T cell help is limiting. We therefore favor a model of conditional humoral response triage, in which innate inputs change the relative probabilities of alternative outcomes rather than imposing a uniform activation or differentiation program(*10, 41, 42*).

An additional layer of regulation may operate through the signals that activated B cells provide to other immune cells. CD80 and CD86 were differentially regulated by combined BCR and TLR stimulation, while CD200, the ligand for inhibitory CD200R, became prominent under selected combinations of stimuli. In our previous work, LPS also increased CD200R expression on B cells, and CD200–CD200R engagement inhibited antigen-driven T cell activation in a defined experimental system (*43*). Thus, TLR-mediated signals can regulate this inhibitory pathway at the level of both ligand and receptor expression, suggesting a potential role in shaping B cell fate. The importance of this pathway in host–pathogen interactions is underscored by the evolutionary acquisition of CD200 homologues by viruses and their exploitation of host immunoregulatory mechanisms through both CD200R-dependent and CD200R-independent strategies (*44–46*). Together, these observations suggest that innate signals fine-tune humoral immune responses by regulating not only the activation state of B cells but also the balance of costimulatory and inhibitory signals that these cells deliver to and receive from other immune cells.

The potential consequences become clearest when the immediate value of an antibody differs from its longer-term value. Early, relatively unselected output may provide a critical advantage during a fast-moving infection, yet the same conditions may reduce opportunities for affinity-based competition or durable memory formation. Experimental studies of antigen strength and TLR-driven influenza responses support the biological plausibility of this balance, but they also caution against equating extrafollicular differentiation with inferior protection(*9, 41*). T cell-independent pathways can establish long-lived plasma cells, and appropriately linked BCR and TLR ligands can elicit mutated, class-switched, neutralizing antibodies without conventional T cell help(*12, 47*). In severe COVID-19, pronounced extrafollicular responses correlated with both neutralizing antibodies and disease morbidity, illustrating that the magnitude of early humoral activation is not itself a measure of clinical benefit(*48*). Our findings suggest a mechanism through which the availability and quality of T cell help could be altered before cell fate is decided.

The different requirements for B cell survival and subsequent output also refine the metabolic interpretation of a second signal. In the LPS experiments, TRIF-deficient cells retained substantial viability while showing impaired proliferation and IgM accumulation. Thus, successful rescue from the death-associated consequences of BCR engagement cannot be assumed to confer full effector competence(*49*). MyD88 may establish a permissive metabolic and survival state, while additional inputs, including TRIF, help determine how effectively viable cells can deploy that state. This is not a strict molecular division between survival and differentiation: both adaptors can affect overlapping responses, and culture IgM concentration reflects cell number as well as secretion per cell. Nevertheless, the distinction fits recent evidence that LPS-driven proliferation involves dynamic metabolic demands and that metabolic constraints can reshape cytokine receptor signaling(*7, 15, 22, 50*). A testable extension is that the quality of an innate second signal may be determined not only by whether it stops the metabolic clock, but by the biosynthetic and signaling capacity it leaves behind.

The adaptor analyses expose another reason why the overall strength of a TLR response is a poor guide to its consequence. MyD88 accounted for much of the early LPS-associated transcriptional reorganization, whereas a much smaller TRIF-sensitive group included several strongly induced interferon-responsive genes. That asymmetry matters because the reach of a transcriptional program is not proportional to its gene count: a relatively restricted cytokine-associated branch can influence many cells beyond the initially stimulated population. Furthermore, MyD88 and TRIF need not operate as independent, additive pathways. Indeed, their functional hierarchy reversed depending on the output: MyD88 was permissive for TLR4-driven survival and effector responses, whereas TRIF was permissive for IFN-β secretion, with MyD88 regulating its amplification during combined TLR stimulation.

Prior B cell studies found overlapping requirements for class switching and even opposing adaptor contributions to ICOS ligand regulation(*26, 27, 51*). The concept of signaling bifurcation extends beyond the existence of two adaptors. Honda and Sasai, Linehan, and Iwasaki demonstrated that subcellular localization and trafficking can separate inflammatory and type I interferon outputs downstream of TLR9 in dendritic cell systems, despite signaling through MyD88 in both cases(*52, 53*). TLR4 likewise links endosomal trafficking to TRIF-associated signaling, although internalization and endosomal signaling are not necessarily equivalent events(*54, 55*). These precedents raise the possibility that ligand delivery and intracellular itinerary contribute to the divergent outputs of B cells, without establishing that the trafficking mechanisms observed in dendritic cells operate identically here.

Type I interferon offers a concrete way for such signaling differences to acquire a second life. The critical inference from our final experiments is not simply that TLR3-stimulated B cells make IFN-β, or that added IFN changes surface markers. It is that part of the TLR3-associated surface response depends on signaling through IFNAR. An initially receptor-restricted encounter with microbial material can therefore produce a diffusible signal that reaches B cells exposed to different amounts of antigen or innate ligand. Whether this occurs primarily through autocrine or neighboring-cell responses remains unresolved. Higher extracellular IFN-β in IFNAR-deficient cultures is compatible with impaired receptor-mediated ligand capture and internalization, but does not separately measure production and clearance(*38–40*). An IFN-β feedback requirement has also been reported for murine TLR7 responses(*56*). More broadly, type I IFN can favor plasma cell differentiation in one setting, establish distinct memory states in another, and contribute to defective antibody selection during persistent infection(*19, 57*). Its role may therefore be best understood as context-dependent modification of a response already underway, rather than a universally activating or inhibitory second signal.

The developmental stage of the responding B cell may be particularly important for understanding autoimmunity. Studies in patients with IRAK4 or MyD88 deficiency established that innate-signaling pathways help remove developing autoreactive B cells, and work on TLR9 ligand sequestration has linked this process to access of endogenous nucleic acids to the appropriate intracellular receptor compartment(*58, 59*). Yet mature B cells that have escaped developmental checkpoints may use related signals for survival or differentiation. This offers a plausible resolution of the apparent paradox between the protective contribution of innate sensing to central tolerance and its capacity to sustain potentially harmful peripheral responses. The reduction in aberrant differentiated B cell compartments in our unimmunized adaptor-deficient mice is compatible with the latter role, although constitutive knockout phenotypes cannot establish B cell-intrinsic causation or prove that the remaining cells are autoreactive. In human lupus, TLR7-responsive extrafollicular populations provide a relevant pathological example; conversely, TLR7 and TLR9 exert opposing effects on inflammatory disease despite their shared MyD88 usage(*28, 34, 60–65*). The balance between protection and pathology may thus be determined as much by the checkpoint at which innate sensing operates as by the receptor engaged.

The chemical and physical presentation of innate ligands offers a further potential control point. CXCL4 provides a striking example of context dependence: sequestration of TLR9 ligands has been implicated in impaired central B cell tolerance, whereas CXCL4-organized DNA complexes can amplify type I interferon responses in plasmacytoid dendritic cells(*58, 66*). These are different cellular systems, but their contrasting outcomes emphasize why nominal ligand identity is not enough. In our earlier work, altering CpG class and lipid formulation similarly exposed B cell IFN responses not predicted by conventional mitogenic stimulation(*18*). B cell state can impose an additional filter, as suggested by the Notch2-dependent acquisition of TLR3 responsiveness in selected B cell populations(*24, 67*). We speculate that during inflammation, local concentrations of nucleic-acid-binding proteins, antigen-associated structures, and cellular differentiation states together help define which TLR signaling branch is accessible. This hypothesis requires direct trafficking and compartment-specific signaling measurements before it can be treated as a mechanism.

These distinctions have practical consequences for vaccine design. An adjuvant should not be judged solely by early B cell proliferation, cytokine output, or even total antibody concentration. The desired endpoint may be rapid protection, sustained high-affinity neutralization, broad memory, or some combination, and the optimal balance need not be the same for all pathogens. The contrast between impaired antigen presentation under some CpG conditions and effective germinal center responses with differently formulated or antigen-linked TLR9 agonists is therefore instructive rather than contradictory(*11, 21, 47*). Antigen linkage, exposure duration, tissue distribution, and simultaneous T cell help could alter both the cells that receive the signal and the checkpoints on which it acts. The distinct responses to LPS, isolated lipid A and MPLA reinforce the same lesson: biochemical TRIF bias described for an adjuvant preparation does not mean independence from MyD88 for every B cell function, and agonist behavior in purified follicular B cells cannot be extrapolated directly to vaccine performance in an intact organism(*32, 33*).

Collectively, our findings establish that TLR signals do not simply amplify or attenuate B cell activation but reshape its functional outcome. Through the interplay of BCR signaling, MyD88- and TRIF-dependent pathways, and cytokine feedback, innate immune recognition can uncouple B cell expansion and antibody production from the capacity to engage cognate T cell help, thereby shaping both the direction and magnitude of humoral immunity.

## Materials and methods

### Animals and Cells

C57BL/6 (Stock No.: 00664), B10.BR (Stock No.:00465), TRIF KO (Stock No: 005037), MyD88 KO (Stock No: 009088) were purchased from Jackson Laboratory. Hen egg lysozyme (HEL)-specific BCR transgenic mice (MD4) and type I interferon receptor (IFNAR) KO were purchased from Taconic Farms. HEL-specific TCR transgenic mice (3A9) were provided by I. Gery (NEI, NIH). MD4 mice were kept HEL BCR hemizygous and either on MHC class II A^b^ haplotype for *in vitro* B cell stimulation or in MHC class II A^b^ × A^k^ haplotype for B cell-T cell co-culture experiments-by breeding with C57BL/6 or B10.BR, respectively. MyD88 and TRIF double KO (dKO) animals were generated in-house by breeding the relevant strains. All mice were bred and maintained at NIAID and The Ohio State University (OSU) animal facilities according to Animal Care and Use Committee (ACUC) standards. Experiments involving mice were approved by NIH and OSU ACUC.

B cells and naïve T cells were purified from mouse spleens using negative magnetic selection strategies described previously (*7, 68*). For naïve follicular splenic B cell isolation, biotinylated anti-CD9 (MZ3) and anti-CD93 (AA4.1) were added to the depletion cocktail to remove marginal-zone and transitional B cells, respectively. The target population was CD19⁺B220⁺CD93⁻CD9⁻. Cells were maintained *in vitro* in complete culture medium (RPMI 1640 supplemented with 10% fetal calf serum, 10 mM HEPES pH 7.3, 50 U/mL penicillin, 50 μM streptomycin, 2 mM L-glutamine, 0.1 mM non-essential amino acids, 1 mM sodium pyruvate and 50 μM β-mercaptoethanol) in a humidified 5% CO_2_ tissue culture incubator at 37 °C unless otherwise specified.

Unless otherwise indicated, cultures received CpG oligodeoxynucleotide (1 µM), polyinosinic-polycytidylic acid (poly(I:C), 10 µg/mL), lipopolysaccharide (LPS, 10 µg/mL), or combinations of these stimuli. Anti-mouse IgM (5 µg/mL) was added to engage the B cell receptor (BCR). Medium alone and anti-IgM alone served as controls. For cytokine stimulation, WT B cells were cultured for 24 h with IFN-α/β (400 U/mL) or IL-6 (5 ng/mL), with or without anti-IgM.

Bone marrow was flushed from femurs with cold complete culture medium and gently pressed through a 70-µm cell strainer. For peritoneal lavage, 5 mL of cold, filtered PBS containing 1% BSA was injected into the peritoneal cavity of a euthanized animal. After gentle abdominal massage, the lavage fluid was aspirated and passed through a 70-µm cell strainer. Both cell suspensions were centrifuged at 500 × g for 5 min under refrigeration. Bone marrow pellets were treated with 1 mL of ACK erythrocyte lysis buffer for 1 min on ice. Peritoneal cell pellets were treated with ACK buffer for 3 min on ice. Three volumes of cold complete culture media were added to each sample, and cells were centrifuged under the same conditions and resuspended in complete culture medium.

### B cell subset analysis and antibody barcoding

Cell suspensions from the spleen, bone marrow, and peritoneal lavage were gated on live singlets. In spleen, CD19⁺ cells were analyzed for naive (IgM⁺IgD⁺), isotype-switched (IgM⁻IgD⁻) and germinal-center (GL7⁺CD95⁺) populations. The fractions expressing IgG1, IgG2b, IgG2c or IgG3 were determined within switched germinal-center B cells. Plasma-lineage cells were identified as B220ˡᵒ/⁻CD138⁺ and expressed as a fraction of live splenocytes or bone marrow cells. The CD95/GL7 and B220/CD138 gates follow our previous analyses of murine humoral responses(*10, 11, 69*). Additional B cell subset distributions are shown in Supplementary Fig. 5.

For surface profiling, cells from each 24-h culture were labeled with a distinct combination of fluorescent antibodies before pooling(*70*). Anti-B220 conjugated to Alexa Fluor 647, BV421 or BV785 distinguished culture conditions. In the adaptor comparison, anti-CD45 conjugated to Alexa Fluor 488 or BV650 provided additional genotype labels. Cells were incubated with the barcode antibodies, Fc receptor block and fixable near-infrared viability dye for 20 min at 4 °C. Washed samples were pooled, distributed among wells and stained with one phycoerythrin (PE)-conjugated test antibody per well for 25 min at 4 °C. Cells were washed and fixed with 4% paraformaldehyde. Live singlets were assigned to their source samples by their barcode fluorescence. Mean fluorescence intensity (MFI) was determined for each test antibody within each barcode.

MFI values were arcsinh-transformed (cofactor = 150) and each surface marker’s MFI was normalized to its matched isotype control. Log fold changes (LFCs) were calculated relative to unstimulated cells of the same genotype (Fig. 5k for adaptor comparison). Expression heatmaps show marker-wise Z scores (Figs. 1a, 5k, 8c and 9c). For Figs. 5k,l, 8c,e and 9c,d and Supplementary Fig. 9e,f, markers were retained if |LFC| > 0.3 in at least one condition or genotype in the corresponding experiment. PCA in Figs. 5j and 8d used arcsinh-transformed, isotype-normalized LFCs from all measured markers. Each point in the corresponding principal-component analyses represents one sample.

### B cell proliferation, viability and ELISA

Follicular B cells were labeled with Cell Proliferation Dye eFluor 450 before culture. In Fig. 2a, fivefold serial dilutions of each TLR ligand were tested with or without anti-IgM. At 48 h, the percentage of divided B cells was determined from dye dilution among live cells. In the TLR4 titrations (Fig. 4a,b), WT, MyD88-deficient and TRIF-deficient B cells were stimulated with LPS, *Escherichia coli* lipid A, *Salmonella minnesota* lipid A or monophosphoryl lipid A (MPLA) at the concentrations shown. Viability was measured by exclusion of fixable near-infrared dye, and the divided fraction was measured within the viable gate.

Culture supernatants were assayed for mouse IgM, IL-6, TNF-α, IL-2 or IFN-β by analyte-specific ELISA(*10, 18*). IgM was measured over eight days in the WT ligand-combination experiments, which were performed without anti-IgM. For the TLR4 agonist comparison, 1 × 10⁵ cells in 200 µL per well received LPS (10 µg/mL) or an individual lipid A preparation (5 µg/mL). Supernatants were collected on days 2, 4 and 6. IL-6, TNF-α and IL-2 were measured at 20 h in the ligand-combination screen. IFN-β was measured at 20 h in WT and adaptor-deficient cultures (Fig. 8a,b) and at 6 and 24 h in WT and IFNAR-deficient cultures stimulated with poly(I:C), alone or with LPS (Fig. 9a,b).

### Antigen trafficking, peptide presentation and cognate CD4 T cell responses

Biotinylated HEL was complexed with pHrodo Red avidin to monitor delivery of BCR-bound antigen to acidic compartments(*10*). MD4 follicular B cells were incubated with the probe on ice, washed, and warmed to 37 °C with or without CpG, LPS, or poly(I:C). pHrodo fluorescence was measured by flow cytometry over 110 min. For surface peptide-MHC II measurements, I-Aᵏ-expressing MD4 follicular B cells were incubated with native HEL (1.5 µg/mL) for 24 h with or without a TLR ligand. Cells were stained sequentially with unconjugated monoclonal antibody AW3.18, specific for HEL₄₈-₆₂-I-Aᵏ complexes, biotinylated rat anti-mouse IgG1 (clone RMG1-1; BioLegend), and PE-conjugated streptavidin (BioLegend), with washing between steps. The AW3.18 hybridoma was provided by Paul A. Roche (NCI/NIH), and the antibody was purified by Larry Lantz (NIAID/NIH). A matched mouse IgG1κ isotype control was stained using the same detection procedure. Surface peptide-MHC II expression was quantified as the ratio of AW3.18 staining MFI to isotype-control MFI(*10, 31*).

Naive HEL-specific CD4 T cells were isolated from 3A9-B10.BR mice by immunomagnetic negative selection using the laboratory’s naive CD4 T cell isolation procedure(*7, 10, 71*). Proliferation dye-labeled T cells were cultured for 72 h with an equal number of I-Aᵏ-expressing MD4 follicular B cells under the antigen and TLR ligand conditions shown in Fig. 2e-g. The fraction of CD4 T cells completing at least three divisions was scored by dye dilution. Surface CD44 was measured within the CD4 T cell gate.

### Extracellular flux and intracellular protein staining

For acute flux measurements, 5 × 10⁵ follicular B cells were plated per well in 180 µL in a Seahorse extracellular flux plate(*7, 72*). After baseline oxygen consumption rate (OCR) and extracellular acidification rate (ECAR) were established, 20 µL of a tenfold ligand stock or medium was injected. Oligomycin, 2,4-dinitrophenol and antimycin A plus rotenone were then injected in sequence. OCR was recorded in pmol/min and ECAR in mpH/min. Maximal respiratory and glycolytic capacities were derived from the OCR and ECAR traces, respectively (Fig. 3a-d).

To measure transporter and mitochondrial protein abundance, B cells were cultured for 24 h with the indicated ligands, fixed, permeabilized and stained for GLUT1, GLUT3, VDAC1/porin, TOM20, mitofilin and cytochrome c oxidase subunit IV (COX IV)(*7, 73*). Marker intensities in Fig. 3h-m are shown as mean fluorescence intensity (MFI). TOM20 staining was measured separately in WT and adaptor-deficient B cells after culture with medium, LPS, anti-IgM or anti-IgM plus LPS (Fig. 7f).

### Metabolic profiling and nutrient uptake

Cellular metabolic dependence was assessed using the SCENITH assay (*74*), which evaluates the relative contributions of glycolysis and mitochondrial ATP production to cellular energy metabolism by measuring changes in puromycin incorporation following metabolic inhibition. B cells were cultured in triplicate at 2.5 × 10⁵ cells per well in 96-well plates for 24 h. Cells were then incubated for 15 min at 37 °C with medium, 100 mM 2-deoxy-D-glucose (2-DG), 1 µM oligomycin A, or both inhibitors. An equal volume of puromycin solution was added to give 10 µg/mL puromycin for a further 30 min at 37 °C. Cells were washed, stained for viability and surface markers in the presence of Fc receptor block for 25 min at 4 °C, and then fixed and permeabilized for 30 min at room temperature with the Foxp3/Transcription Factor Staining Buffer Set. Incorporated puromycin was detected with Alexa Fluor 647-conjugated anti-puromycin (2A4, 1:1,000) for 1 h at 4 °C. Puromycin MFI was measured by flow cytometry in each inhibitor condition.

Amino acid uptake was measured with the Dojindo Amino Acid Uptake Kit (UP04). B cells were cultured in triplicate at 2.5 × 10⁵ cells per well, washed three times in warm HBSS and equilibrated in HBSS for 5 min at 37 °C. Cells received a 5-min pulse of boronophenylalanine at 37 °C. Parallel wells received HBSS as a blank. After three washes, cells were incubated with detection probe for 5 min at 37 °C and analyzed immediately by flow cytometry.

For glucose analogue uptake, B cells were stimulated for 24 h at 4-6 × 10⁶ cells per well in six-well plates. Cells were then incubated for 1 h at 37 °C in glucose-free PBS containing 20 mM HEPES, 1% BSA, 1 mM CaCl₂ and 1 mM MgCl₂. 2-NBDG was added to 150 µM. Triplicate aliquots were collected every 15 min for 2 h, quenched with ice-cold PBS and washed. Fluorescence was measured in viable cells after exclusion of DRAQ7-positive events (3 µM DRAQ7). The 120-min MFI was used for the genotype comparison in Fig. 7i.

### Assessment of mitochondrial dysfunction, mitochondrial ROS, and intracellular calcium

Following 24 h of stimulation, mitochondrial injury, mitochondrial ROS production, and intracellular calcium were assessed in viable B cells by flow cytometry using MitoTracker Green FM (MTG), MitoSOX Red, and Fluo-4FF AM (Thermo Fisher Scientific), respectively, following our established protocols(*7*). Briefly, viability-stained cells were incubated with 40 nM MTG for 30 min at 37 °C; MitoSOX staining was performed with 5 μM dye in HBSS for 30 min at 37 °C. Fluo-4FF AM staining was performed as previously described. Fluorescence was reported as mean fluorescence intensity (MFI) in viable B cells.

Importantly, MTG was used as an experimentally validated indicator of mitochondrial dysfunction, not mitochondrial mass, in activated B cells. We previously established that mitochondrial mass and biogenesis increased following CpG stimulation, as determined independently by mitochondrial protein abundance, mitochondrial DNA, and high-resolution microscopy, without a corresponding increase in MTG fluorescence. Conversely, BCR stimulation markedly increased MTG staining in association with mitochondrial swelling, disrupted cristae, mitochondrial ROS accumulation, and abnormal calcium homeostasis(*7*). Independent studies further demonstrate the association of MTG fluorescence with mitochondrial injury or oxidative stress(*75–78*). MTG has also been incorporated into complementary flow-cytometric assessments of dysfunctional mitochondria in B cells(*75, 79, 80*).

### Bulk RNA sequencing and differential expression

Purified follicular B cells were plated at 5 × 10⁶ cells per well in tissue culture-treated six-well plates. WT cells received medium or LPS (10 µg/mL) for 4 h. MyD88-deficient, TRIF-deficient and double-knockout cells received LPS for the same interval. Cells were washed and frozen as pellets of 5 × 10⁶ cells for poly(A)-selected mRNA library preparation and pair-end Illumina sequencing by Azenta Life Sciences (GENEWIZ). Following RNA quality control, three biological replicates per group were selected for library preparation, except for the LPS-treated MyD88-deficient group, for which two were retained (14 libraries in total). The target depth was approximately 20 million reads per sample.

Adapter sequences and low-quality bases were trimmed from paired-end reads using Trimmomatic (v0.36). Trimmed reads were aligned to the Ensembl Mus musculus GRCm38 reference genome assembly using STAR (v2.5.2b), and gene-level counts were generated from uniquely mapped exonic reads grouped by gene_id using featureCounts (Subread v1.5.2).

Gene-level differential expression was analyzed with DESeq2 in R 4.2.2(*81, 82*). All ten pairwise contrasts among the five groups were evaluated and log₂ fold changes were moderated using ashr. The WT LPS response was calculated relative to unstimulated WT cells. Each LPS-treated knockout was compared with LPS-treated WT cells to assess genotype-associated differences. Differentially expressed genes met both a Benjamini-Hochberg-adjusted P < 0.05 and an absolute log₂ fold change > 1. Supplementary Document 1 reports all genes meeting the adjusted-P criterion before applying the fold-change cutoff. Volcano plots (Supplementary Fig. 6) display ashr-moderated log₂ fold changes against −log₁₀ Benjamini–Hochberg-adjusted P values (padj). For the UpSet analysis, genes passing both thresholds were assigned to mutually exclusive intersections across the three knockout-versus-stimulated-WT contrasts, irrespective of direction (Supplementary Document 1).

Ensembl identifiers were mapped to mouse gene symbols with AnnotationDbi::mapIds and org.Mm.eg.db (key type ENSEMBL, column SYMBOL)(*83*). Unmapped genes retained their Ensembl identifiers. Gene Ontology enrichment was evaluated using clusterProfiler::enrichGO (org.Mm.eg.db, Benjamini–Hochberg-adjusted P < 0.05) separately for genes with increased or decreased expression in each contrast across the biological process and molecular function ontologies(Supplementary Figs. 7 and 8) (*84*). The expression heatmaps were generated with pheatmap from variance-stabilized counts and display gene-wise Z scores with hierarchical clustering by Ward’s method(*85, 86*). Raw sequencing reads and processed count matrices have been deposited in the NCBI Gene Expression Omnibus (GEO) (accession number pending).

### Flow Cytometry

Flow cytometry data were acquired using a three-laser BD LSR II, a five-laser BD LSRFortessa X-20, or a five-laser BD FACSymphony A3 (BD Biosciences) operated with BD FACSDiva software. Gating and mean fluorescence intensity (MFI) measurements were performed using FlowJo (v10.8). For antibody-based barcoding experiments, data normalization and subsequent computational analyses were performed in R (v4.2.2).

### Statistical analysis

Baseline cell frequencies were compared across genotypes by one-way ANOVA with Tukey’s multiple-comparisons test. Two-way ANOVA with Tukey’s multiple-comparisons test was used for the contrasts identified in the individual flow cytometry and ELISA figure legends. In the tissue phenotyping experiments, each point represents one mouse and error bars show SEM. For culture experiments, the legends specify the replicate unit, number of independent experiments, and error bars for each panel. RNA-seq P values were adjusted for multiple comparisons as described above. GraphPad Prism software (version 10.6.1) was used for data displays and statistical analyses.

### Antibodies and assay reagents

**Table M1.** Antibody and reagent identifiers.

| **Isolation, barcoding and subset phenotyping antibodies: target (clone; fluorophore, supplier/catalog). BL=BioLegend; BD=BD Biosciences; Inv=Invitrogen; JIR=Jackson ImmunoResearch.** |  |
|---|---|
| B220 (RA3-6B2): AF488 Inv 53-0452-82, BV785 BL 103246, APC BL 103212, BUV395 BD 563793; CD138 (281-2): APC-Cy7 BL 142530, BV421 BL 142523; CD1d (1B1): BV711 BD 740711; CD45.2 (104): AF700 BL 109822, AF700 BD 560693, BV421 BL 109832; CD5 (53-7.3): PerCP-Cy5.5 BL 100624, AF647 BL 100613; CD9 (MZ3): biotin BL 124803; CD93 (493): BUV737 BD 741807; Fc block (S17011E): BL 156604; IgG Total: AF647 JIR 115-606-008; IgG1: AF647 JIR 115-605-205; IgG3: AF647 JIR 115-605-209; IgM (RMM-1): PE BL 406508, BV605 BL 406523; LIVE/DEAD: Inv L34976; PDL2 (TY25): BV421 BL 107219; Streptavidin: BUV395 BD 564176. | BP1 (BP-1): BV650 BD 740485; CD19 (6D5): BV605 BL 115540, BV785 BL 115543, AF647 BL 115522; CD21 (7 E9): AF647 BL 123424; CD21 (7G6): BV650 BD 740495; CD23 (B3B4): BV786 BD 563988, BUV396 BD 740216, BV421 BL 101621; CD24 (M1/69): AF488 BL 101816; CD43 (1B11): PE BL 121208; CD80 (16-10A1): PerCP-Cy5.5 BL 104722; CD93 (AA4.1): biotin Inv 13-5892-85; CD95 (Jo2): BV421 BD 562633, BV605 BD 740367; GL7 (GL7): AF488 BL 144612; IgD (11-26c.2a): AF700 BL 405730, APC-Cy7 BL 405715, BV785 BL 405757, BV711 BL 405731; IgG2b: AF647 JIR 115-605-207; IgG2c: AF647 JIR 115-605-208; Ki67 (16A8): AF647 BL 652407. |
| **PE-conjugated surface-screen antibodies: target; BioLegend unless otherwise indicated.** |  |
| Armenian hamster IgG isotype (HTK888; 400907); CD107a (1D4B; 121611); CD107b (M3/84; 108505); CD11c (N418; 117307); CD120b (TR75-89; 113405); CD122 (5H4; 105906); CD126 (D7715A7; 115806); CD135 (A2F10; 135305); CD137L (TKS-1; 107105); CD147 (OX-114; 123707); CD155 (4.24.1; 132205); CD178(FasL) (MFL3; 106605); CD196/CCR6 (29-2L17; 129803); CD23 (B3B4; 101607); CD268 (7H22-E16; 134104); CD272 (8F4; 134803); CD275 (HK5.3; 107405); CD317 (129c1; 127103); CD36 (HM36; 102605); CD365/TIM-1 (RMT1-4; 119505); CD5 (53-7.3; 100607); CD51 (RMV-7; 104105); CD54 (YN1/1.7.4; 116107); CD61 (2C9.G2 (HMβ3-1); 104307); CD62L (MEL-14; 104407); CD63 (NVG-2; 143904); CD66a (MAb-CC1; 134505); CD69 (H1.2F3; 104507); CD90.2 (30-H12; 105307); CD93 (AA4.1; 136503); CD98 (RL388; 128208); CXCR3/CD183 (CXCR3-173; 126505); Galectin-9 (108A2; 137903); GARP (F011-5; 142904); GL7 (GL7; 144607); I-A/I-E (M5/114.15.2; 107607); IgM (RMM-1; 406508); Integrin β7 (FIB27; 121005); LPAM-1 (DATK32; 120605); Notch-2 (HMN2-35; 130707); PIR-A/B (6C1; 144104); rat IgG2aκ isotype (RTK2758; 400508); rat IgG2bκ isotype (RTK4530; 400608). | Allergin-1 (TX83; 141805); CD11a/CD18 (H155-78; 141005); CD132 (TUGm2; 132305); CD138 (281-2; 142504); CD1d (K253; 140805); CD200 (OX-90; 123807); CD200R (OX-110; 123908); CD202b (TEK4; 124007); CD205 (NLDC-145; 138214); CD21/35 (7E9; 123409); CD223/LAG-3 (C9B7W; 125208); CD24 (M1/69; 101807); CD25 (PC61; 102007); CD252 (RM134L; 108805); CD256 (A3D8; 136703); CD262/DR5 (MD5-1; 119905); CD267 (8F10; 133403); CD27 (LG.3A10; 124209); CD274/PD-L1 (MIH7; 155404); CD279/PD-1 (29F.1A12; 135205); CD30 (Mcd30.1; 102306); CD31 (MEC13.3; 102507); CD38 (90; 102707); CD39 (Duha59; 143804); CD40 (3/23; 124610); CD44 (IM7; 103007); CD49b (DX5; 108907); CD49d (9C10 (MFR4.B; 103705); CD49e (5H10-27 (MFR5); 103805); CD49f (GoH3; 313612); CD71 (RI7217; 113807); CD80 (16-10A1; 104707); CD81 (Eat-2; 104905); CD83 (Michel-19; 121508); CD86 (GL-1; 105007); GITRL (YGL 386; 120306); IgD (11-26c.2a; 405705); IL-12Rβ1 (Polyclonal; FAB1998P; R&D); LAP (TW7-16B4; 141404); mouse IgG1κ isotype (MOPC-21; 400112); Notch-1 (HMN1-12; 130607); rat IgG1 isotype (Ebrg1; 12-4301-81; BD); rat IgMκ isotype (RTK2118; 400808). |
| **Culture and stimulation reagents** |  |
| ACK lysis buffer (Gibco A10492-01); fetal bovine serum (Gibco A52568-01); goat anti-mouse IgM F(ab′)<sub>2</sub> (JIR 115-006-020); HBSS (Gibco 14175-095); HEPES (Gibco 15630-080); HMW poly(I:C) (InvivoGen tlrl-pic); L-glutamine (Gibco 25030-081); nonessential amino acids (Gibco 11140-050); penicillin-streptomycin (Gibco 15140-122). | B cell isolation kit (Miltenyi 130-090-862); CpG ODN 1826 (InvivoGen tlrl-1826-1); E. coli lipid A (catalog not specified); E. coli O111:B4 LPS (Sigma L4391-1MG); MPLA (catalog not specified); PBS (Gibco 10010-023); RPMI 1640 (Gibco 11875-093); S. minnesota lipid A (catalog not specified); sodium pyruvate (Gibco 11360-070). |
| **Other detection antibodies and assay reagents.** |  |
| 2-DG and oligomycin A (MedChemExpress); 2-NBDG (MedChemExpress) and DRAQ7 (Abcam ab109202); anti-puromycin-AF647 (2A4; BL 381508); AW3.18 (unconjugated; hybridoma supplied by P. A. Roche); LIVE/DEAD Fixable Near-IR (Thermo Fisher Scientific); MitoSOX Red (Thermo M36008), Fluo-4FF AM (Thermo F23981), SYTOX Blue (Thermo S34857); puromycin (InvivoGen ant-pr-1). | amino acid uptake kit (Dojindo UP04); anti-CD4 (RM4-5) and anti-CD44 (IM7; BL); Foxp3/Transcription Factor Staining Buffer Set (Inv 00-5523-00); mouse IgG1κ isotype control MG1-45 (BL 401402); PE-conjugated streptavidin (BioLegend); pHrodo Red avidin (Thermo Fisher Scientific) and biotin-HEL (Sigma-Aldrich); TOM20 (F10), VDAC1 (N152B/23), COX IV (20E8C12; Abcam). |

## Acknowledgments

We thank Dr. Jerry Lio for his assistance with the SCENITH assays; Drs. Wael N. Jarjour, Benjamin Segal, and Michael N. Sack for providing access to instrumentation; and Dr. Eugene Oltz for helpful discussions.

This work was supported by the Intramural Research Program of the National Institutes of Health, National Institute of Allergy and Infectious Diseases (SKP); startup funds from The Ohio State University College of Medicine (MA and BA); the NIAID New Innovators Award (DP2AI154451; BA); the NIGMS Maximizing Investigators’ Research Award (R35GM155038; MA); and an Ohio State University Infectious Diseases Institute Pilot Grant (MA). TB was supported by the NIH Amgen Scholars Program.

The authors declare no competing interests.

## Author Contributions

Project design: MA and BA. Experiments: SMG, BPT, ASR, TB, RLP, AmS, EE, MP, RM, AnS, SJ, EB, JT, PLC, BA, and MA. Funding acquisition: MA, BA, and SKP. Data analysis: SMG, BPT, ASR, RLP, PLC, SKP, MA, and BA. Manuscript writing: MA, BA, and SMG. Manuscript editing: PLC, MA, BA, and SKP.

## Supplementary figure legends

**Supplementary Figure 1.**
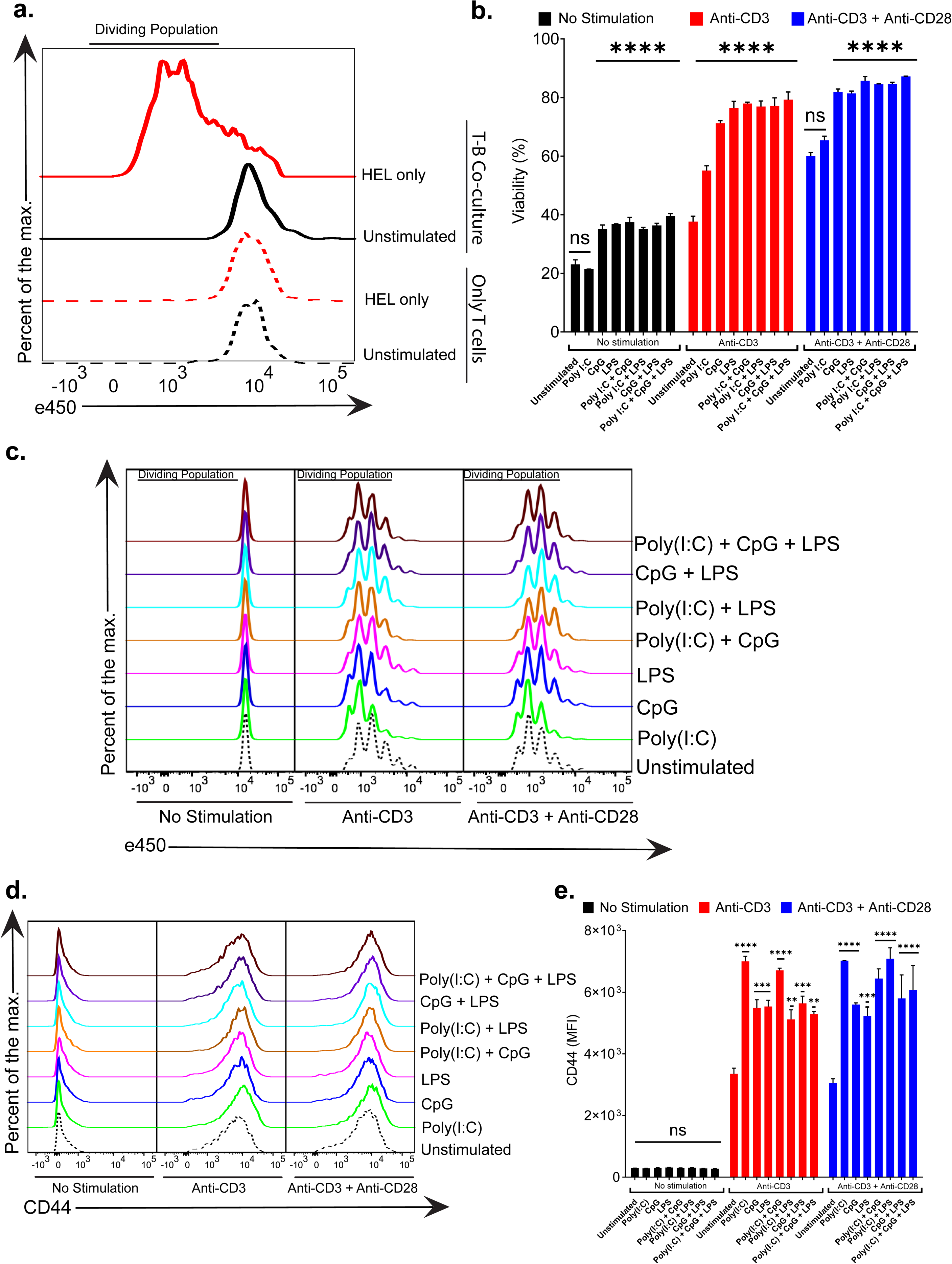
**a)** Representative proliferation-dye histograms of naive HEL-specific 3A9 CD4 T cells cultured for 72 h alone or with I-Aᵏ-expressing MD4 follicular B cells, with or without HEL. Solid traces denote B cell-T cell cocultures, and dashed traces denote T cells cultured alone. Red traces indicate HEL-containing cultures, and black traces indicate cultures without HEL. The dividing population is indicated. **b-e)** Polyclonal naïve CD4 T cells were cultured for 72 h on plates coated with TCR stimulating anti-CD3, or with anti-CD3 plus anti-CD28, in the absence or presence of TLR ligands (1 μM CpG, 10 μg/mL LPS or 10 μg/mL poly(I:C)). Viability **(b)**, representative proliferation-dye histograms **(c)**, representative CD44 histograms **(d)**, and CD44 mean fluorescence intensity (MFI; **e)** were assessed by flow cytometry. Bars and error bars represent mean and SD. ns, P > 0.05; **0.001 < P ≤ 0.01; ***0.0001 < P ≤ 0.001; ****P ≤ 0.0001. Data are representative of two individual experiments performed in duplicate.

**Supplementary Figure 2.**
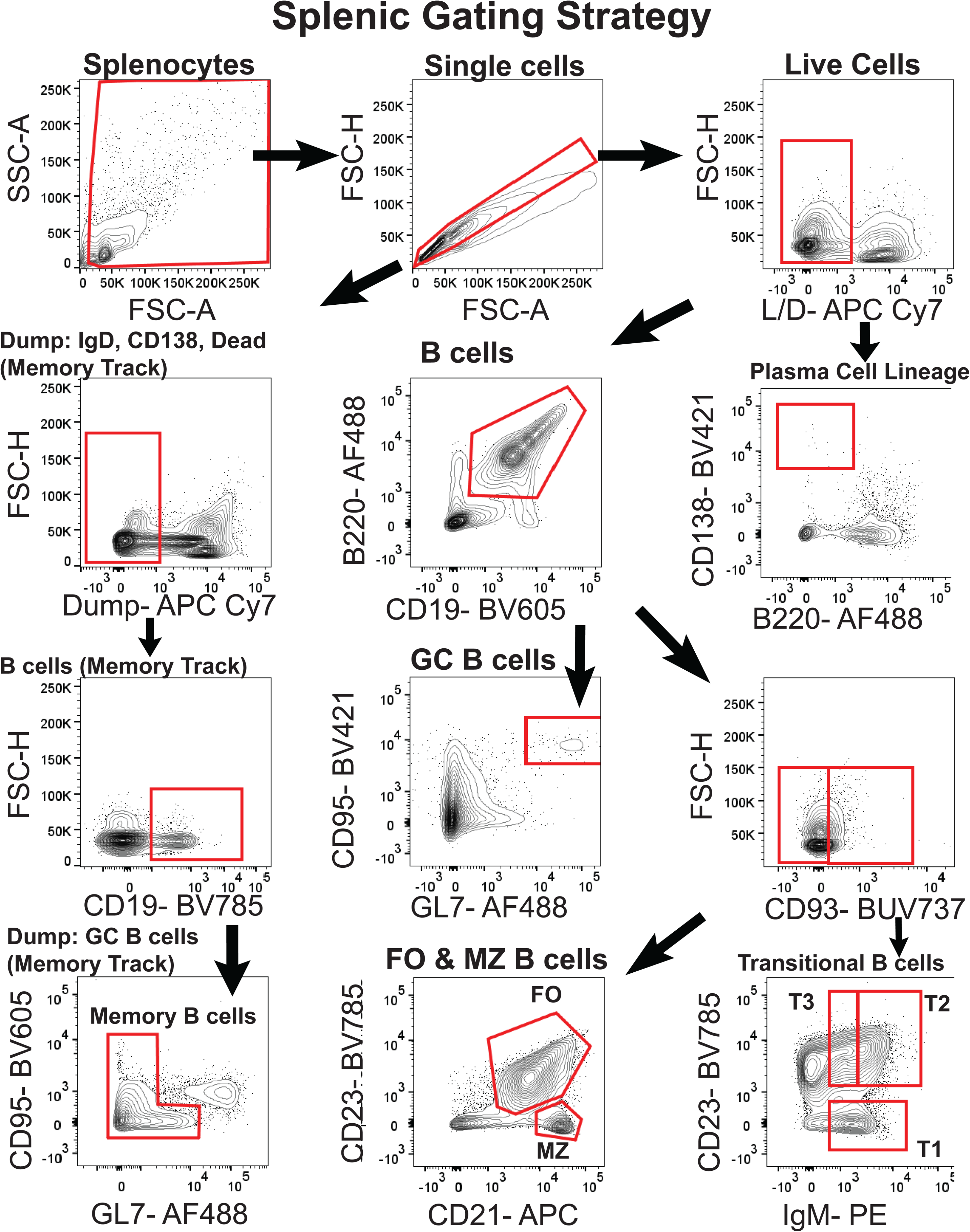
Gating strategy used for distinguishing splenic B cell subsets and plasma cells

**Supplementary Figure 3.**
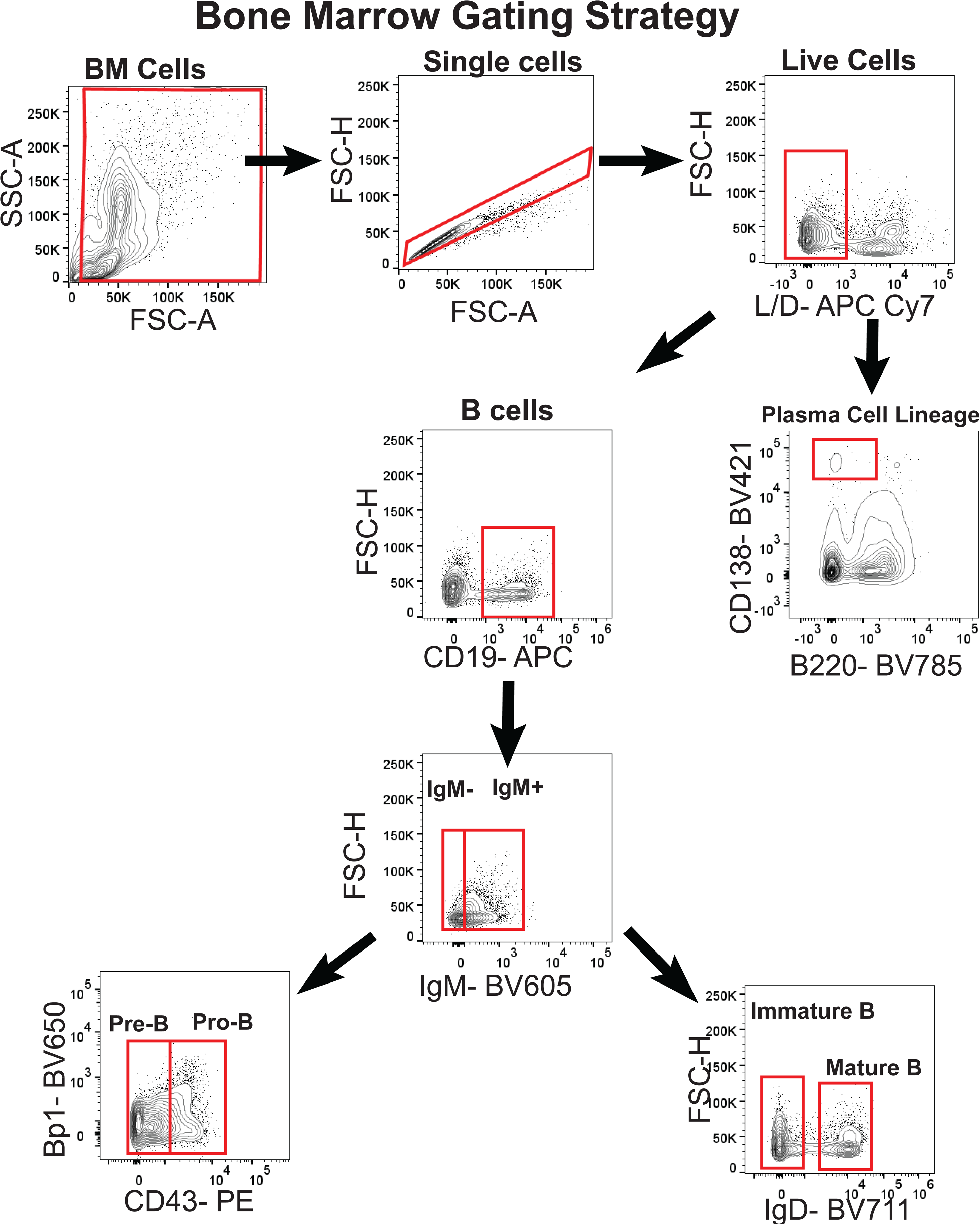
Gating strategy used for distinguishing developing B cells in the bone marrow and bone marrow resident plasma cells

**Supplementary Figure 4.**
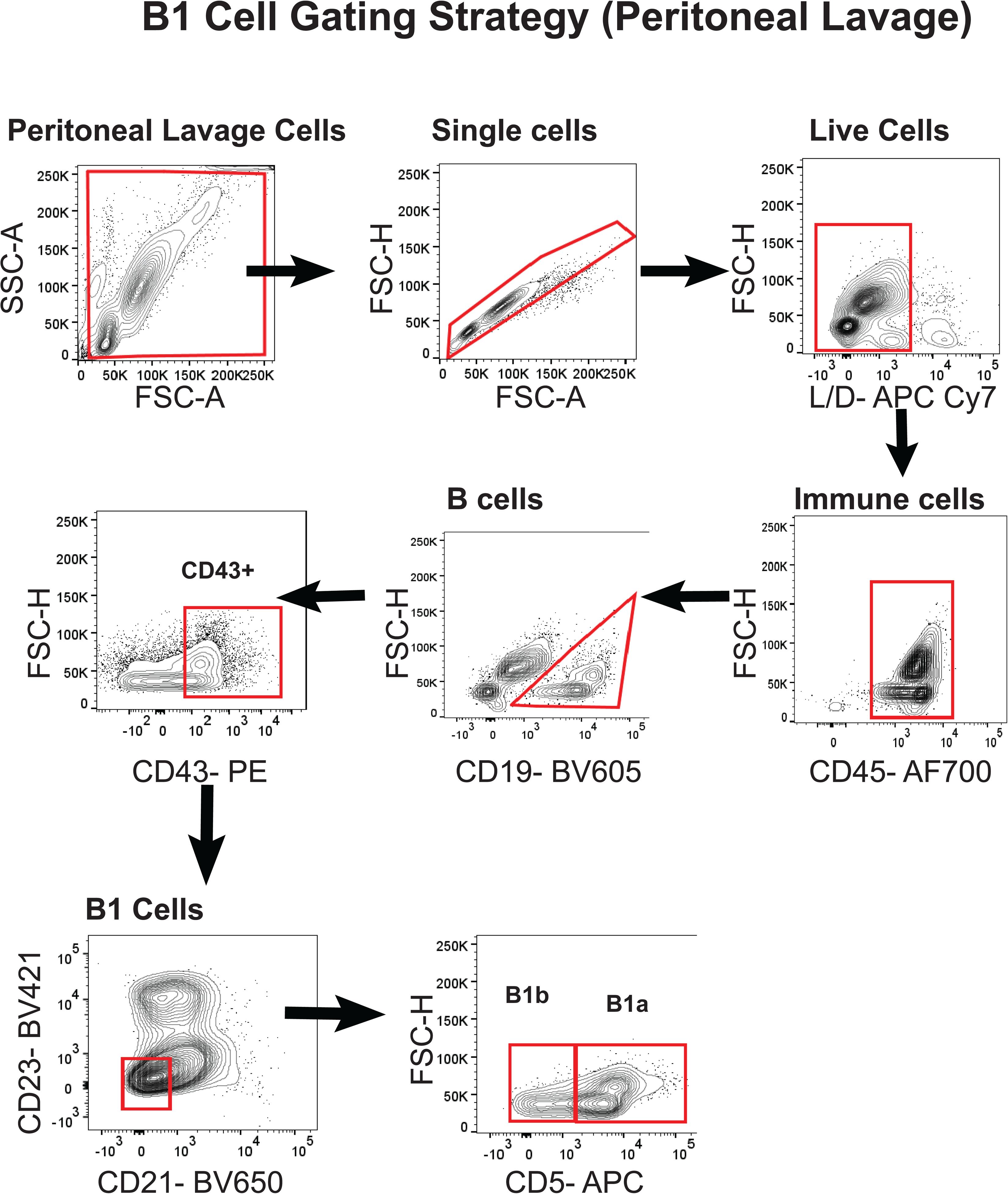
Gating strategy used for distinguishing B1 cells in peritoneal lavage.

**Supplementary Figure 5.**
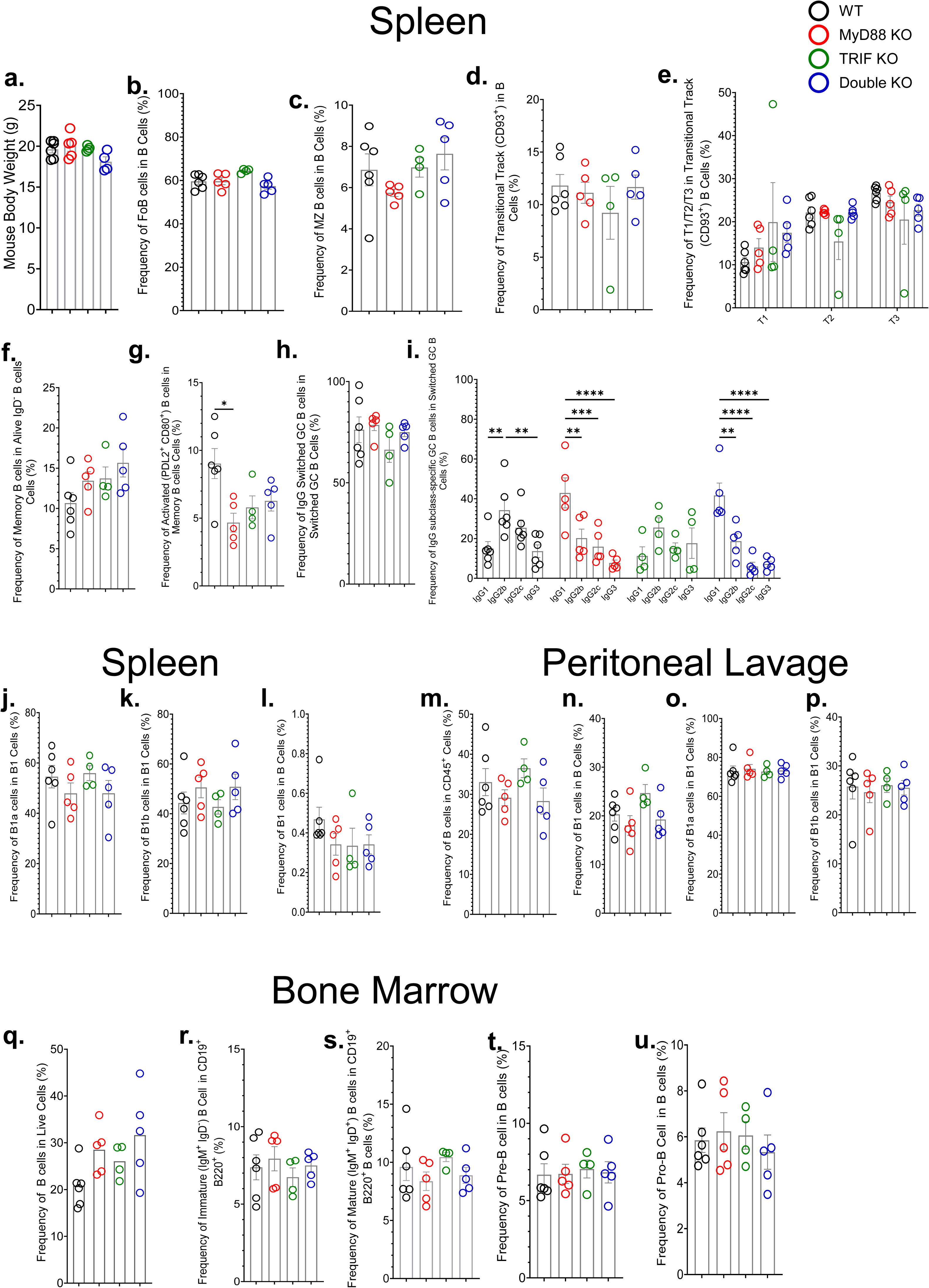
Age- and sex-matched WT, MyD88 KO, TRIF KO, and MyD88/TRIF double-KO (dKO) mice were analyzed without deliberate immunization or infection. **a)** Mouse body weight. **b-i)** Splenic B cell subsets: follicular B cells (FoB) among B cells **(b)**; marginal-zone B cells among B cells **(c)**; CD93⁺ transitional B cells among B cells **(d)**; T1, T2, and T3 subsets among CD93⁺ transitional B cells **(e)**; memory B cells among viable IgD⁻ B cells **(f)**; PD-L2⁺CD80⁺ activated memory cells among memory B cells **(g)**; IgG⁺ cells among isotype-switched germinal-center (GC) B cells **(h)**; and IgG1⁺, IgG2b⁺, IgG2c⁺, and IgG3⁺ cells among switched GC B cells **(i)**. **j-l)** Splenic B1a and B1b cells among B1 cells **(j and k, respectively)**, and total B1 cells among B cells **(l)**. **m-p)** Peritoneal lavage B cells among CD45⁺ cells **(m)**, B1 cells among B cells **(n)**, and B1a and B1b cells among B1 cells **(o and p, respectively)**. **q-u)** Bone-marrow B cells among live cells **(q)**, immature IgM⁺IgD⁻ and mature IgM⁺IgD⁺ B cells among CD19⁺B220⁺ cells **(r and s, respectively)**, and pre-B and pro-B cells among B cells **(t and u, respectively)**. Circles represent individual mice; bars and error bars show means ± SEM. Black, WT; red, MyD88 KO; green, TRIF KO; blue, dKO. Genotypes were compared by one-way ANOVA with Tukey’s multiple-comparisons test. *0.01 < P ≤ 0.05; **0.001 < P ≤ 0.01; ***0.0001 < P ≤ 0.001; ****P ≤ 0.0001.

**Supplementary Figure 6.**
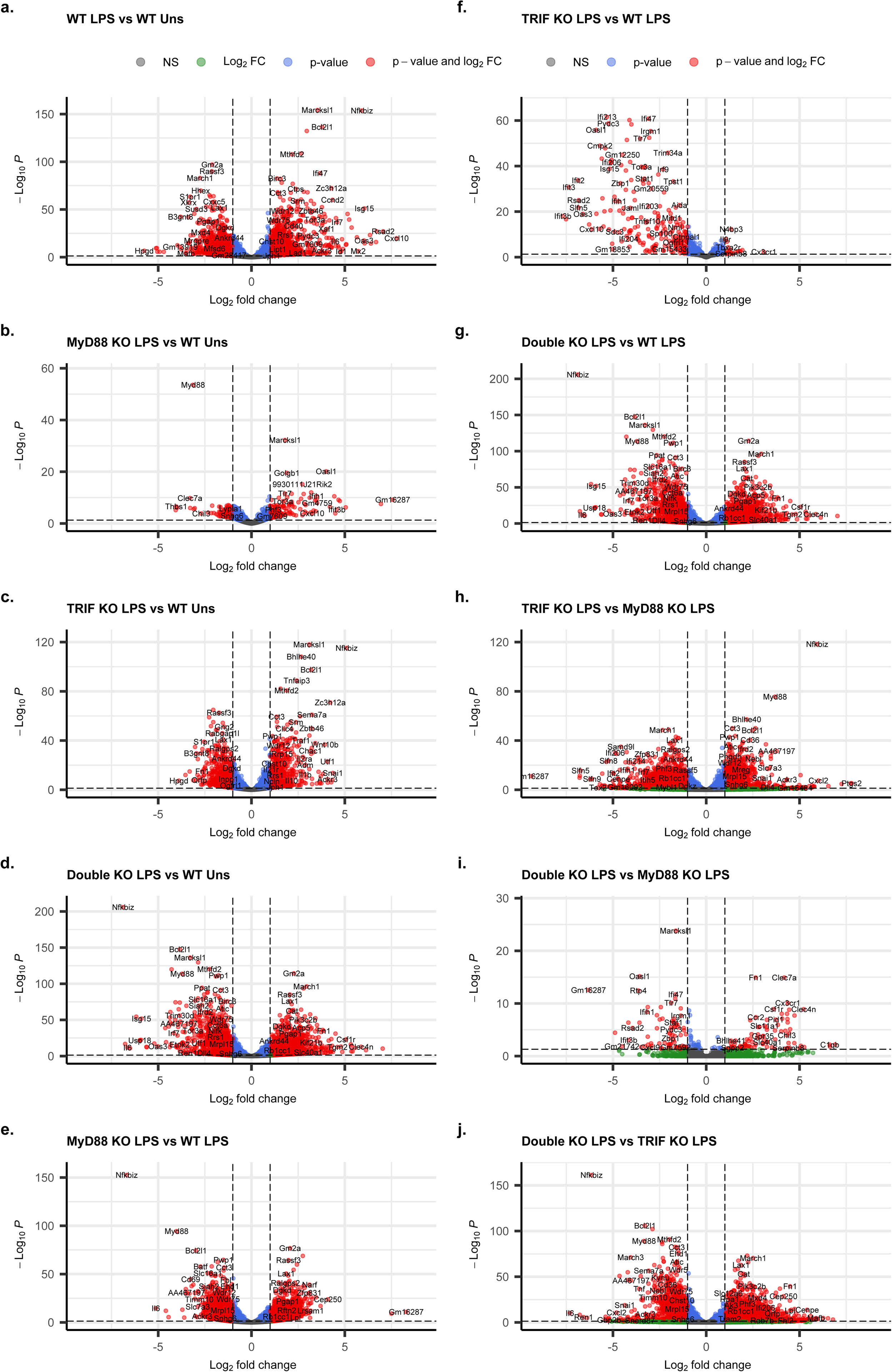
**a-j)** Volcano plots from the RNA-seq experiment outlined in Figure 6. All ten pairwise comparisons among the five groups are shown: unstimulated WT versus LPS-treated WT (a), MyD88 KO (b), TRIF KO **(c)**, or dKO **(d)**; LPS-treated WT versus LPS-treated MyD88 KO **(e)**, TRIF KO **(f),** or dKO **(g)**; LPS-treated MyD88 KO versus LPS-treated TRIF KO **(h)** or dKO **(i)**; and LPS-treated TRIF KO versus LPS-treated dKO **(j)**. Positive log₂ fold changes indicate higher transcript abundance in the second group named in each comparison. Each point represents a gene; the vertical axis shows −log₁₀ P. Colors distinguish the significance and fold-change categories indicated in each plot, and dashed lines mark the plotted thresholds. Gene-level results are provided in Supplementary Document 1.

**Supplementary Figure 7.**
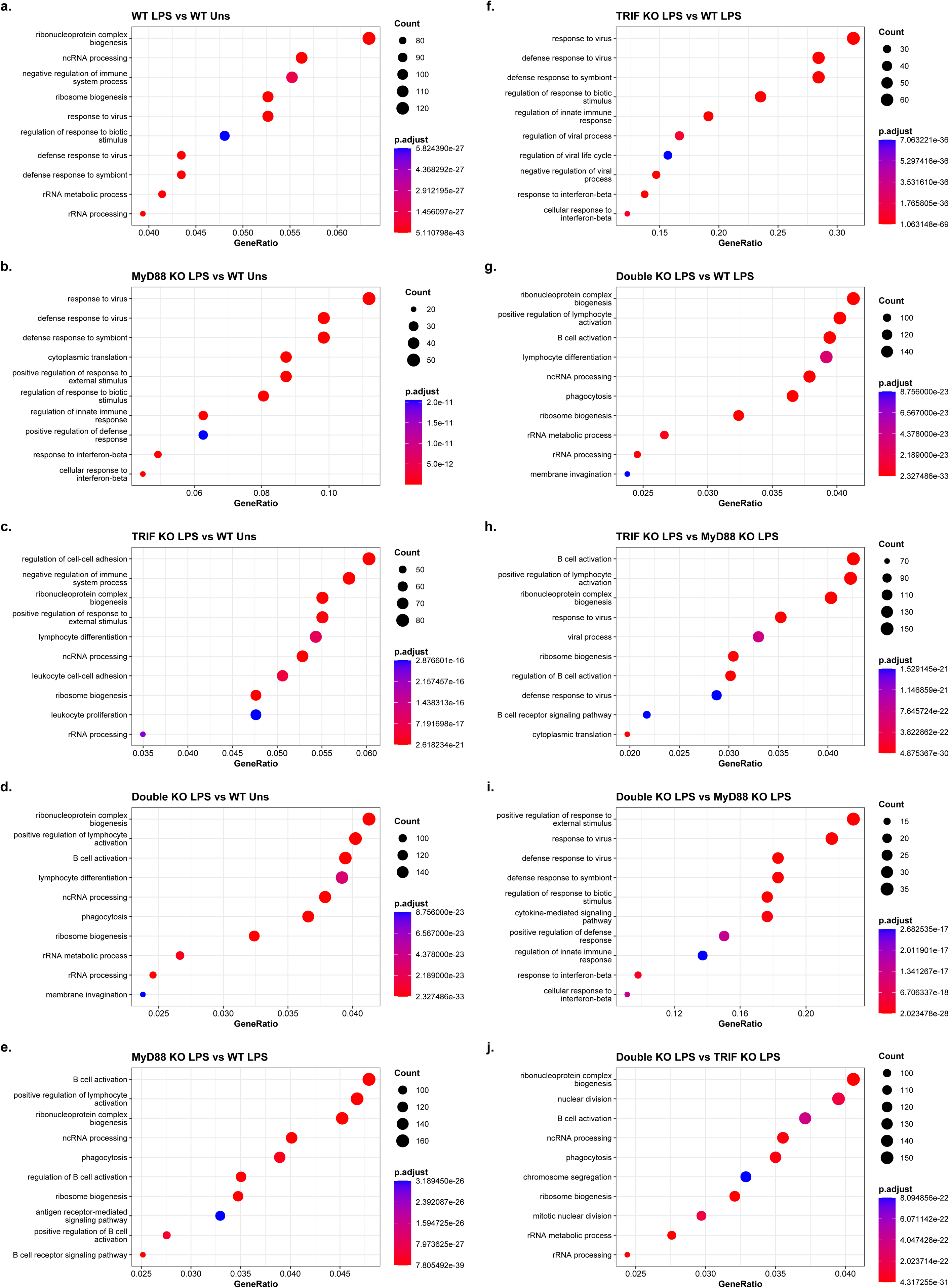
**a-j)** Gene Ontology biological-process enrichment was analyzed for the transcriptomic comparisons described in Fig. 6. Plots show comparisons of unstimulated WT cells with LPS-treated WT **(a)**, MyD88 KO (b), TRIF KO (c), or dKO cells (d); LPS-treated WT cells with LPS-treated MyD88 KO **(e)**, TRIF KO **(f)**, or dKO cells **(g)**; LPS-treated MyD88 KO cells with LPS-treated TRIF KO **(h)** or dKO cells **(i)**; and LPS-treated TRIF KO cells with LPS-treated dKO cells **(j)**. The horizontal axis shows the gene ratio, dot size indicates the number of genes associated with each term, and color indicates the adjusted enrichment P value.

**Supplementary Figure 8.**
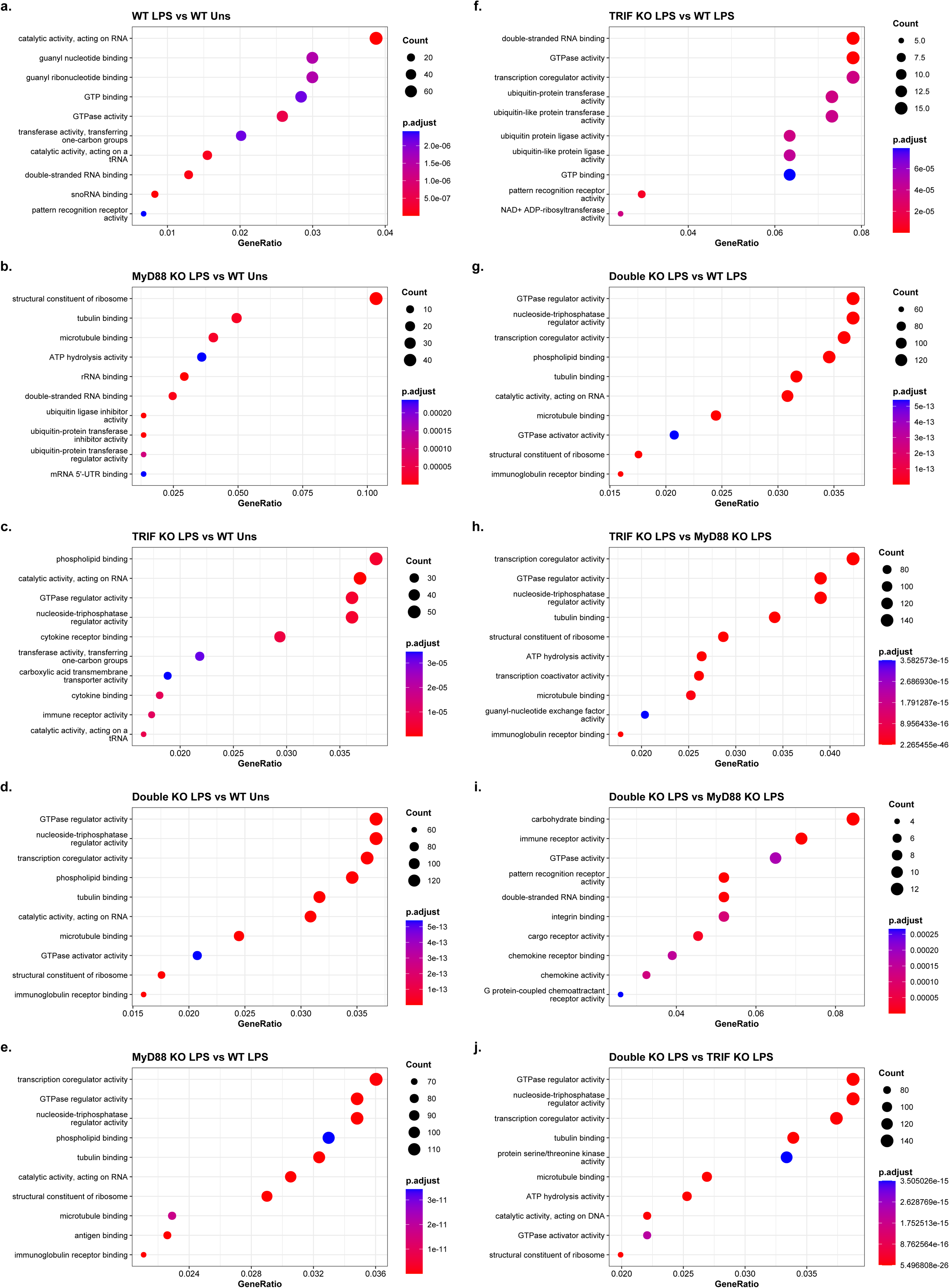
**a-j)** Gene Ontology molecular-function enrichment was analyzed for the transcriptomic comparisons described in Supplementary Fig. 6. Comparisons are arranged in the same order: the left column, from top to bottom, shows unstimulated WT versus LPS-treated WT, MyD88 KO, TRIF KO, or dKO, followed by LPS-treated WT versus LPS-treated MyD88 KO. The right column, from top to bottom, shows LPS-treated WT versus LPS-treated TRIF KO or dKO, MyD88 KO versus TRIF KO or dKO, and TRIF KO versus dKO. All knockout samples were LPS-treated. The horizontal axis shows the gene ratio, dot size indicates the number of genes associated with each term, and color indicates the adjusted enrichment P value.

**Supplementary Figure 9.**
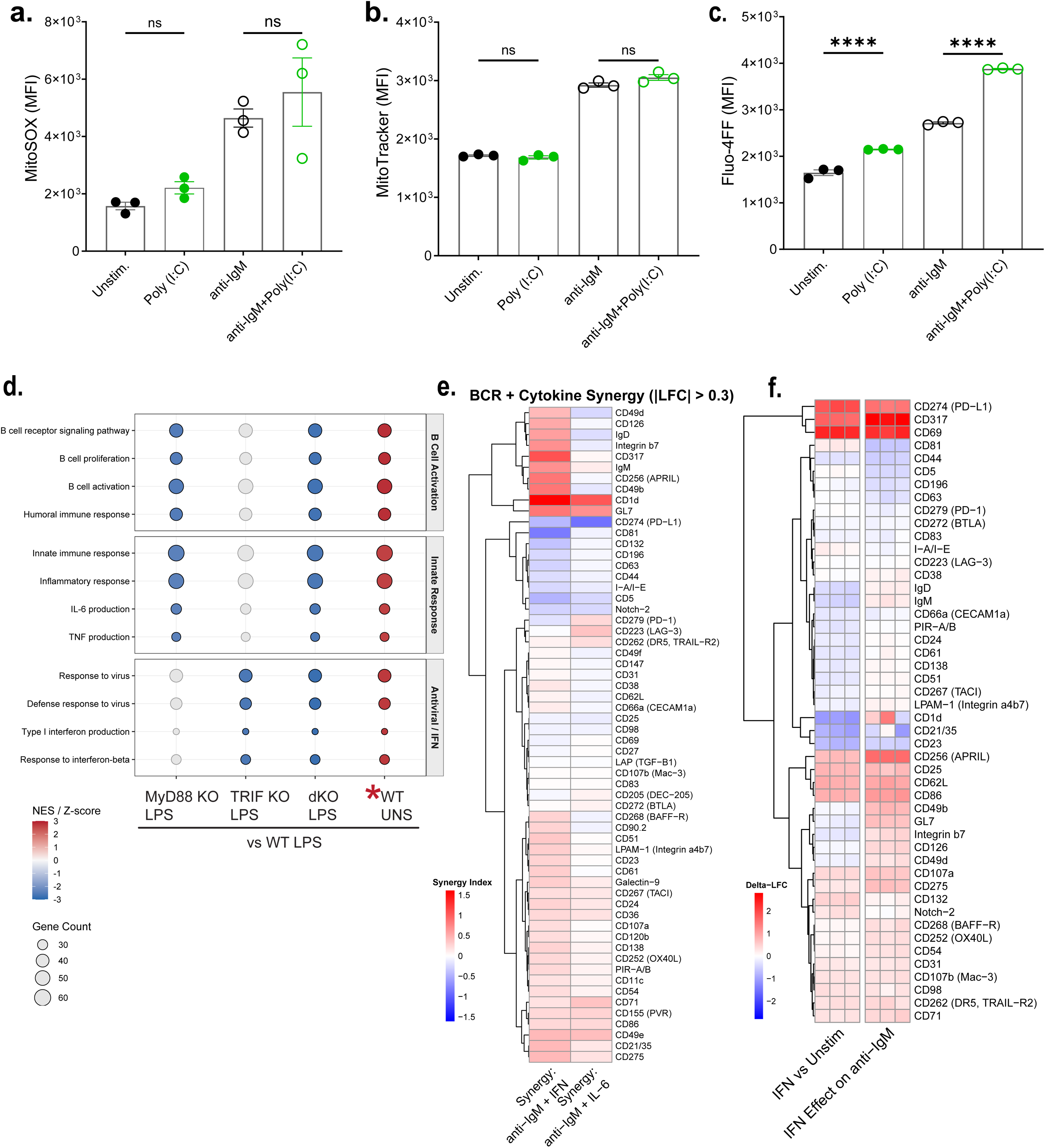
B cell responses to poly(I:C) and cytokines were assessed by flow cytometry, and transcriptional responses to LPS were assessed by bulk RNA sequencing. **a–c)** Mean fluorescence intensity of MitoSOX Red (a), MitoTracker Green FM **(b)**, and Fluo-4FF AM **(c)** was measured in viable B cells cultured for 24 h in medium, with poly(I:C), with anti-IgM, or with anti-IgM plus poly(I:C). The indicated comparisons show the effect of adding poly(I:C) in the absence or presence of anti-IgM. **d)** Selected Gene Ontology terms related to B cell activation, innate responses, and antiviral or interferon responses in the RNA-seq experiment described in Fig. 6. The first three columns show LPS-treated MyD88 KO, TRIF KO, and dKO cells, respectively, relative to LPS-treated WT cells. The asterisk marks the fourth column, which compares LPS-treated WT with unstimulated WT. Circle size denotes gene count. Red and blue indicate positive and negative normalized enrichment scores (NES; calculated via Gene Set Enrichment Analysis on ranked differentially expressed genes), respectively, with color intensity indicating score magnitude and gray circles indicating P > 0.05. **e–f)** Both heatmaps use the 24-h WT B cell surface-marker profiles from Fig. 8c–e. Log fold changes (LFCs) were calculated from isotype-normalized fluorescence relative to unstimulated controls. Markers were selected using |LFC| > 0.3. **e)** Surface-marker synergy indices for anti-IgM combined with IFN-α/β (IFN) or IL-6. Synergy index = LFC(anti-IgM + cytokine) − [LFC(anti-IgM) + LFC(cytokine)]. **f)** Effect of IFN-α/β on surface-marker expression in resting and BCR-stimulated B cells. IFN effect (resting) = LFC(IFN). IFN effect (BCR-stimulated) = LFC(anti-IgM + IFN) − LFC(anti-IgM).

